# Psychedelics flatten the brain’s energy landscape

**DOI:** 10.64898/2026.12.11.773331

**Authors:** Jordan O’Byrne, George Blackburne, Christopher Timmermann, Rosalind G. McAlpine, Pedro A.M. Mediano, Jeremy I. Skipper, Robin L. Carhart-Harris, Suresh D. Muthukumaraswamy, Karim Jerbi

**Affiliations:** Department of Psychology, Université de Montréal, Montreal, QC, Canada; MILA, Université de Montréal, Montreal, QC, Canada; Department of Experimental Psychology, University College London, London, UK; Department of Computing, Imperial College London, London, UK; Division of Psychiatry, Department of Brain Sciences, Centre for Psychedelic Research, Imperial College London, London, UK; Clinical, Educational and Health Psychology, University College London, London, UK; Department of Neurology, University of California San Francisco, San Francisco, CA, USA; School of Pharmacy, Faculty of Medical and Health Sciences, University of Auckland, Auckland, New Zealand

**Keywords:** criticality, spin glass, psychedelics, energy landscape, MEG, antiepileptics

## Abstract

Beyond their well-known ability to profoundly alter consciousness, psychedelic drugs are increasingly showing promise as a single-dose treatment for depression, addiction and other resilient psychological disorders [1–7]. With the increasing integration of psychedelic-assisted therapy into clinical practice [8], a mechanistic explanation of the therapeutic property of psychedelics is long overdue. Here, we uncover a robust flattening of the brain’s rugged energy landscape under psychedelics, offering a potential mechanistic account of their therapeutic effect. A formalism borrowed from statistical physics, energy landscapes arise from the complex interplay of positive and negative couplings in a network. Analyzing resting-state electrophysiological brain recordings from 118 participants across five psychedelic and two non-psychedelic drugs, we find substantial landscape flattening under psychedelics but not controls. Energy landscape flattening (ELF) enables the brain to overcome hitherto insurmountable energy barriers and find new, potentially more adaptive energy minima—providing a mechanism for psychedelics’ apparent capacity to help patients break out of negative thought patterns and behavioural ruts [9, 10]. We further clarify the mechanism behind this flattening by demonstrating that psychedelics attenuate strong local neural couplings, which in turn shifts the brain’s dynamical regime away from a critical point in the phase space and into a disordered regime. We show that through this shift, the optimal input sensitivity of the critical point gives way to a broadened exploration of the topography of the energy landscape. Together, these results present ELF as a simple and parsimonious mechanistic model for the therapeutic and consciousness-altering properties of psychedelics, one that may also shed light on the more general mechanisms of typical and altered cognition.

## Main

Psychedelic drugs have a unique confluence of properties; not only do they dramatically alter conscious experience, but a rapidly mounting number of clinical trials indicate that a single high dose can produce sustained antidepressant, anxiolytic and anti-addictive effects [1–7]. The mechanism of this therapeutic action is still not comprehensively understood. The molecular target of classic psychedelics such as LSD, psilocybin and N,N-dimethyltryptamine (N,N-DMT or DMT) is the serotonin 2A (5-HT_2A_) receptor, although 5-methoxy-N,N-DMT (5-MeO-DMT) also displays high affinity for the serotonin 1A receptor, and the atypical psychedelic ketamine primarily blocks the N-methyl-D-aspartate (NMDA) receptor. At the whole-brain level, psychedelics broadly increase disorder (i.e., entropy, asynchrony or randomness) in spontaneous brain activity [11–18]. Yet these observations alone offer little explanatory power as to psychedelics’ therapeutic effects. In other words, there remains an explanatory gap between the functional alterations (e.g., neuromodulation or disordered brain activity) and therapeutic efficacy, particularly given that the therapeutic effects of psychedelics far outlast their acute functional consequences [19].

The answer, we propose, may lie in energy landscapes. In the energy landscape of a system—the terrain-like map of all possible states of the system, where the height of a given state represents its improbability, or *energy* —the evolving current state of the system acts like a rolling ball, attracted to low-energy valleys and reined in by high-energy barriers. If these barriers are too high, the system can become trapped in a local minimum of its own landscape. This phenomenon, it has been argued, may be at the root of some forms of mental illness, wherein the brain state trajectory cannot escape the bounds of its overly steep local landscape [9]. This could potentially manifest, for example, as chronic rumination or persistent compulsions and addictive behaviours.

The action of psychedelics on the brain, therefore, may be to effectively flatten the brain’s energy landscape, lowering energy barriers and thereby allowing the brain to loosen or escape its usual patterns of cognition and behaviour [20–22]. Where these usual patterns were maladaptive or experienced as negative, the psychedelic experience—especially when properly guided by a practitioner—may then greatly facilitate relocation to a more positive, adaptive region of the brain’s energy landscape. This process is akin to annealing in metallurgy, wherein a metal is heated then slowly cooled in order to let it settle into a more favourable, lower-energy internal configuration [23]. Elegant as this hypothesis may be, which we may call the energy landscape flattening (ELF) hypothesis, there is still little evidence that psychedelics flatten the brain’s energy landscape [22, 24, 25]. A primary reason for this is the difficulty of finding and measuring the relevant energy landscape in the brain. We propose looking instead to a framework implicit in many neural network models, though little known in neuroscience: the spin-glass energy landscape. [26–29].

Any network composed of a mixture of undirected positive and negative couplings, as with typical functional connectivity, can be said to have the spin-glass property and therefore intrinsically possesses a spin-glass energy landscape [26, 30]. In this landscape, network states that have high energy are those in which a large number of node pairs are in activation states at odds with their respective couplings (examples being two negatively coupled nodes that are simultaneously firing, or two positively coupled nodes where only one is firing). The unique feature of spin glass-like networks is that when coupling strengths are large, high-energy network states become inevitable, as it becomes impossible to satisfy the many entangled and interfering couplings all at once [26]. The result is a rugged energy landscape, with a multitude of metastable energy minima separated by high-energy barriers. In such landscapes, the system tends to become trapped within these minima, just as pathological brains may become trapped in their ruts. One way out is to increase disorder in the system, as psychedelics appear to do to the brain [11–16, 31]. Because disorder effectively reduces coupling strengths by increasing noise, its consequence is to ease tension in the network, thereby eroding away energy barriers and generally flattening the landscape. The system, or the brain, may then more easily escape its ruts. The spin-glass energy landscape therefore represents a mechanism by which psychedelic-induced disordered brain dynamics may bring about a therapeutic effect. As an additional advantage, the spin-glass model itself, from which this energy landscape is derived, happens to be the information-theoretically most parsimonious model that is consistent with observed means and correlations in a network [32, 33].

Here, by analyzing magnetoencephalography (MEG) and electroencephalography (EEG) recordings of 118 participants under the influence of one of five psychedelic drugs, namely LSD, psilocybin, DMT, 5-MeO-DMT and ketamine, each versus placebo or drug-free rest, we tested the novel hypothesis that the brain’s spin-glass energy landscape is flattened under the influence of psychedelics. We found strong evidence that this is the case for all five psychedelics—the first such evidence to our knowledge. By contrast, repeating the analysis for two non-psychedelic drug datasets (the antiepileptic drugs tiagabine and perampanel) yielded no such flattening, but rather a steepening of the landscape. Furthermore, by reconstructing the spin-glass model’s phase diagram, which ties energy landscapes to changes in the coupling weight distribution, we found an explanation for psychedelic-induced flattening in terms of the shifting of brain dynamics towards the disordered regime, which was in turn induced by an attenuation of strong local couplings. This same shift in the phase diagram also resulted in changes in the distances to two types of critical point [34, 35], and in the case of LSD, it relocated dynamics to a region of the phase diagram where the full topography of the energy landscape is maximally expressed. Together, these results provide strong support for the ELF hypothesis of psychedelic action, casting light on the mechanism of their putative therapeutic effect. Furthermore, this work spotlights the spin-glass model as a powerful abstraction for understanding altered states of consciousness, mechanistically explaining qualitative changes in cognition in terms of the collective effect of altered neural couplings.

## The spin-glass energy landscape

Preprocessed, whole-head electrophysiological data from each recording session of each participant were individually fitted to the spin-glass model using maximum entropy (MaxEnt) methods. MaxEnt methods are a data-driven approach that finds the least structured (most entropic) model that reproduces observed means and correlations in multivariate data [32, 36]. Fitting yielded one vector of regional activation means **h** and one matrix of inter-regional coupling weights **J** per condition per participant, where the regions are macroscopic patches of cortical surface in sensor space. For all recordings, the fitting algorithm converged within an error margin on the order of the measurement uncertainty (*ε* < 1 × 10^−8^; see Model fitting by pseudo-likelihood maximization).

To estimate the steepness (or flatness) of the energy landscape underlying each recording, we calculated the energies of individual randomly generated configurations (states) using the Ising energy equation (see Estimating the steepness of the energy landscape). Generating the entire energy landscape for a network larger than few dozen nodes is computationally unfeasible, given the combinatorial explosion of the number of possible configurations (which grows as 2^*N*^ where *N* is the number of nodes in the network). We therefore employed a random sampling approach. For each recording of each dataset, we randomly generated 10^6^ spin vectors and calculated the energy for each one based on the respective spin-glass models parametrized by **h** and **J**. We then took the standard deviation of the sample energies *σ*_*E*_ as an estimate of the steepness of the landscape. Scaling stability analyses indicated that these estimates were representative of the true standard deviation of the energy landscape, converging to a stable estimate at between 10^4^ and 10^5^ samples (see Estimating the steepness of the energy landscape and Supplementary Fig. 1). In a parallel analysis, we also measured the change in local variance of the energy landscape, with nearly identical results to *σ*_*E*_ (see Supplementary Fig. 2).

Remarkably, the subject-wise change in *σ*_*E*_ (Fig. 1a) was significantly decreased for four out of five psychedelics based on two-tailed paired-samples t-tests, with the most pronounced effects observed for LSD (*t*_(18)_ = −7.90, *p* = 2.94 × 10^−7^, Cohen’s *d* = −1.27) and DMT (*t*_(11)_ = −3.31, *p* = 7.00 × 10^−3^, *d* = −1.00), followed by moderate decreases in the ketamine (*t*_(17)_ = −3.36, *p* = 3.74 × 10^−3^, *d* = −0.647) and psilocybin (*t*_(14)_ = −4.32, *p* = 7.12 × 10^−4^, *d* = −0.349) conditions, with 5-MeO-DMT showing a trend in the same direction (*t*_(17)_ = −1.71, *p* = 0.105, *d* = −0.377; all *p* values uncorrected). Meanwhile, *σ*_*E*_ was instead significantly increased for the antiepileptic drugs tiagabine (*t*_(14)_ = 8.39, *p* = 7.85 × 10^−7^, *d* = 1.84) and perampanel (*t*_(19)_ = 2.80, *p* = 0.0114, *d* = 0.510, all *p* values uncorrected; Fig. 1b shows representative slices of energy landscapes for one participant’s LSD vs. placebo recordings, and for another participant’s tiagabine vs. placebo recordings, see Energy landscape construction). Together, these results indicate that, as hypothesized, psychedelics have a strong flattening effect on the energy landscape over brain states, while antiepileptics instead have a strong steepening effect.

**Fig. 1.**
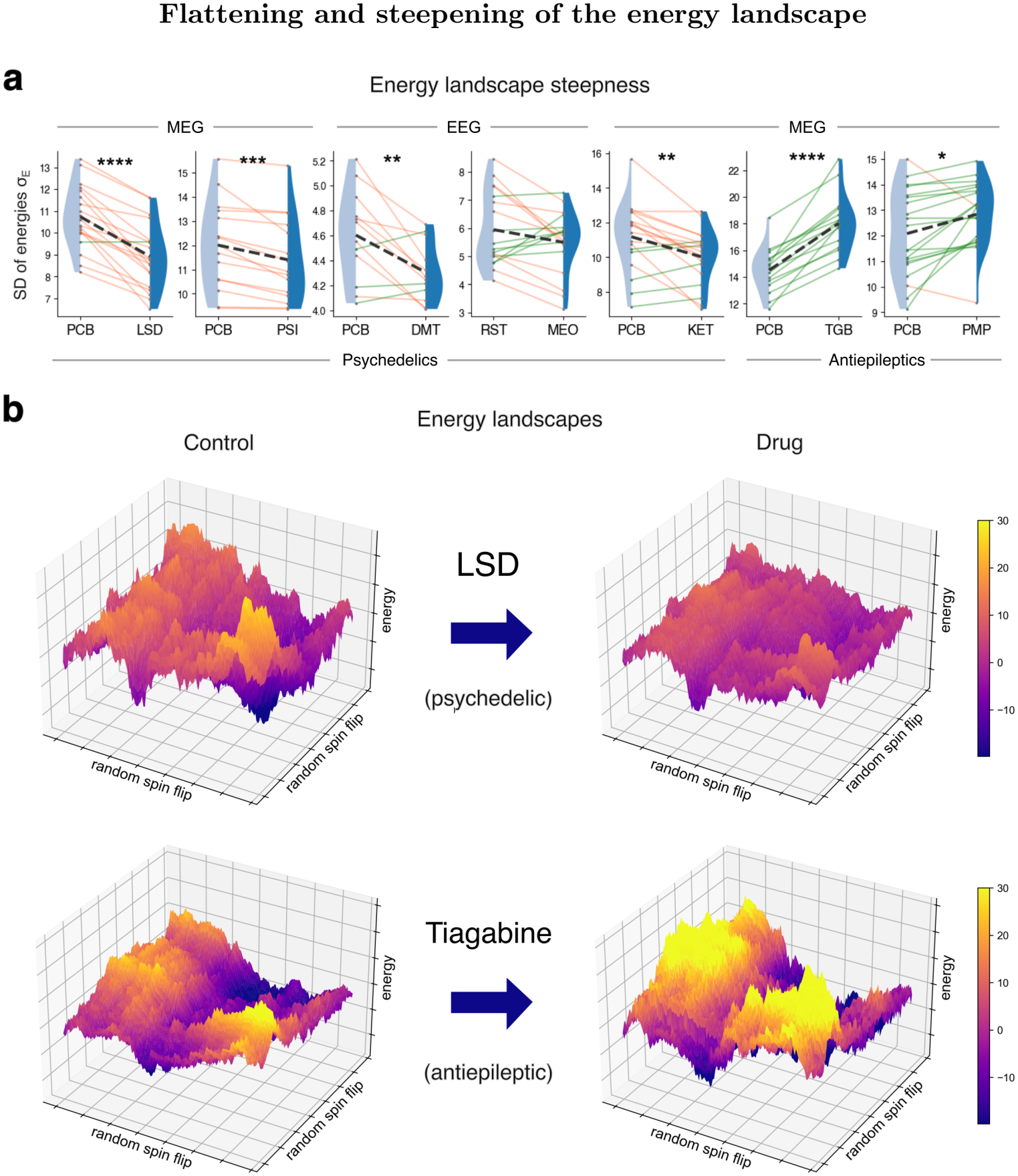
**a**, The standard deviation of sample energies *σ*_*E*_ indexes the flatness/steepness of the energy landscape. Landscapes were significantly flattened under the influence of the psychedelics LSD, psilocybin, DMT and ketamine, while they were significantly steepened for the antiepileptic drugs tiagabine and perampanel. **b**, Arbitrary samples of the energy landscape (see Energy landscape construction) for representative participants of the LSD and tiagabine datasets. Every point on the landscape represents a unique configuration of active and inactive nodes in the full network, with adjacent points on the landscape differing by a change of activity state (i.e. high-firing state or low-firing state) in a single node. The height of each point denotes the energy of the configuration, proportional to the number of unsatisfied couplings between node pairs. Unsatisfied couplings are those where the activity states of the nodes disobey those prescribed by the coupling. Higher-energy configurations are therefore unstable, so the current state of the system acts like a jittery ball rolling through the landscape, attracted to low-energy valleys. The jitter of the ball represents spontaneous background firing, or neural noise, and allows the ball to jump over smaller energy barriers. We see that from control (left column) to drug (right column) condition, the landscape is evenly flattened by LSD (first row) and steepened by tiagabine (second row). KET ketamine, MEO 5-MeO-DMT, PCB placebo, PMP perampanel, PSI psilocybin, RST quiet rest, TGB tiagabine. \**p* < 0.05, \*\**p* < 0.01, \*\*\**p* < 0.001, \*\*\*\**p* < 0.0001, uncorrected.

## Altered local and long-range connectivity

What mechanism underlies these energy landscape dynamics? To understand this, we began by examining the individual weight distributions **J**, which capture pairwise inter-regional couplings. For all recordings, analyses revealed a heavy-tailed distribution, with the Gaussian-like bulk centred just below zero, and a positive heavy tail (Fig. 2a,b). Plotting the connection weight values against the physical distance spanned by the node pairs showed that the positive heavy tail consisted almost exclusively of connections between the most spatially proximal node pairs, while the bulk of weak, mostly negative weights was composed of spatially distal node pairs (Fig. 2c)—validating our inferred connectivity structure with respect to established results from connectomics and whole-brain models [37–40].

**Fig. 2.**
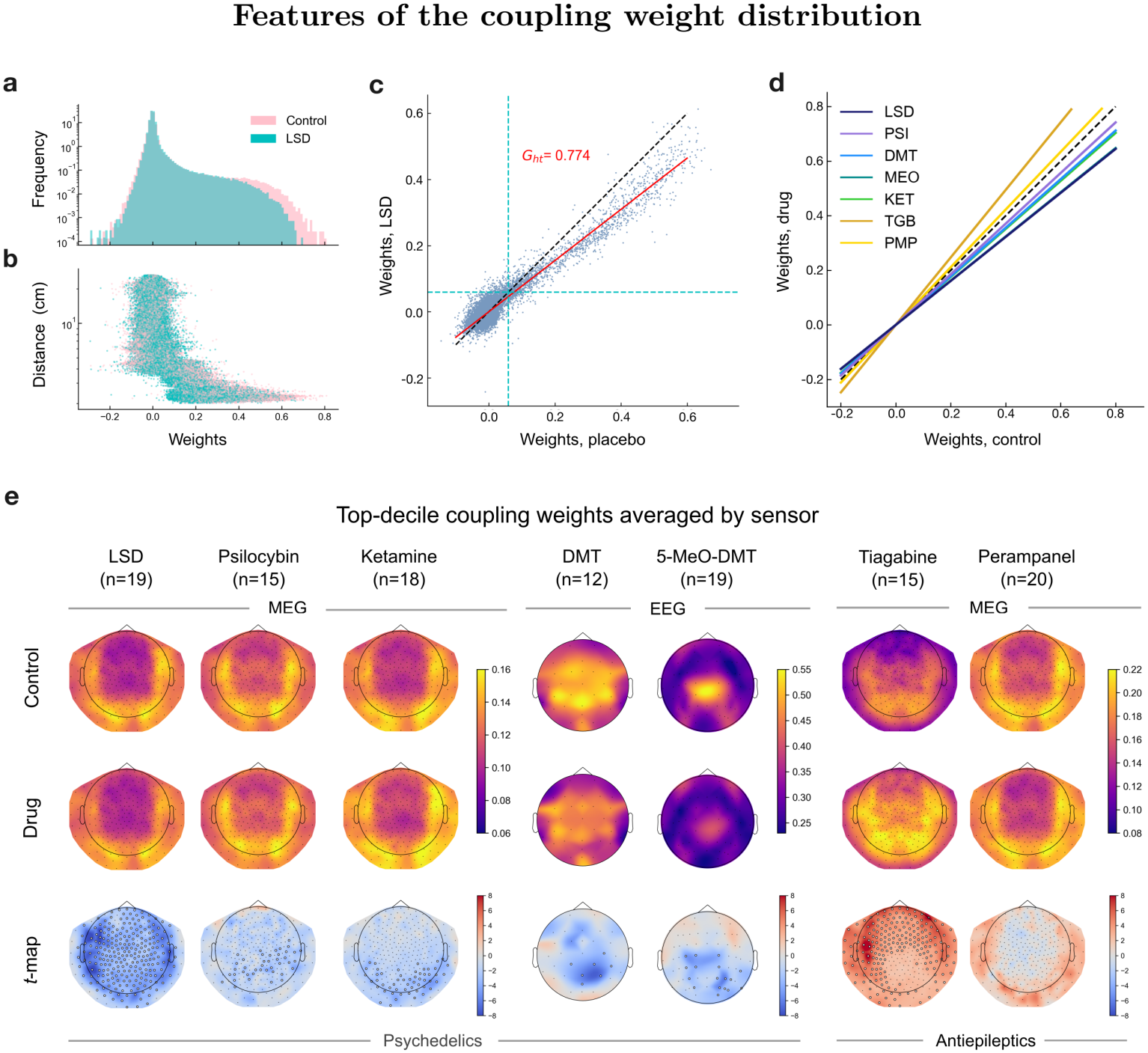
**a**, The distribution of pairwise coupling weights of the inferred spin-glass model, aggregating weights from all LSD study participants. Across participants and conditions, weights invariably assumed a heavy-tailed distribution, with the bulk centred around zero and the tail extending towards large values. Across psychedelic drugs, this heavy tail is seen to retract. **b**, Plotting these same coupling weights against the spatial distance they span, we see a tight inverse relationship between coupling weight and spatial distance, meaning that the heavy tail was composed mostly of nearest-neighbour couplings. **c**, Relationship between the placebo and drug-condition weight values for each node pair, shown for a single representative participant of the LSD dataset. The black dashed line indicates equality between placebo and drug weights. The turquoise dashed lines mark the estimated cutoff between bulk and tail weights (see Estimation of *G*_*ht*_ and *µ*_*bulk*_). For psychedelic drugs, the tail tended to be rotated below the line of equality, indicative of a tail-specific, gain-like effect. This heavy-tail gain *G*_*ht*_ (indicated in red) is estimated by taking the slope of the regression line that best fits the tail points (red line). **d**, Summary of *G*_*ht*_ for each drug dataset. Full lines show the mean *G*_*ht*_ across all participants in each drug dataset. The black dashed line indicates *G*_*ht*_ = 1, i.e., equality between control- and drug-condition weights. Psychedelic drugs all had *G*_*ht*_ values significantly below 1. **e**, Topographic maps of the heavy-tail coupling weights for control (top row) and drug (middle row) conditions, and the associated *t* -values (bottom row). In the upper rows, the heat value represents the sensor-wise average of the top decile of weights (by strength). White dots on the *t*-maps indicate significant clusters (cluster-based permutations *t* -test, 10, 000 permutations, paired-samples, two-tailed, *P* < 0.05; see Table S1 for cluster-wise results). KET ketamine, MEO 5-MeO-DMT, PCB placebo, PMP perampanel, PSI psilocybin, TGB tiagabine.

To examine how psychedelics altered these coupling weight distributions, we plotted the weights inferred from the active (psychedelic) session *J*_*drug*_ against those of the control (placebo or rest) session *J*_*ctrl*_ for each participant (Fig. 2d). We noted two striking behaviours. First, the heavy tail showed a tight linear relationship, meaning that there is a well-defined scaling factor that converts control tail weights to drug tail weights. Second, the slope of this linear fit was slanted below 1, meaning that the strongly positive weights were reduced from control to psychedelic sessions. We termed this scaling factor the gain of the heavy tail *G*_*ht*_, as it scales only the heavy tail weights. We quantified this behaviour by applying linear regression through the origin (RTO) to the tail weights only (see Estimation of *G*_*ht*_ and *µ*_*bulk*_). Goodness of fit for the regression was high for all recordings (median adjusted *R*^2^ = 0.95). By comparing *G*_*ht*_ to 1 (where 1 corresponds to no change), we found that local regions were decoupled for all psychedelics (LSD: *t*_(18)_ = −8.55, *p* = 9.33 × 10^−8^; psilocybin: *t*_(14)_ = −4.49, *p* = 0.00051; DMT: *t*_(11)_ = −6.71, *p* = 3.32 × 10^−5^; 5-MeO-DMT: *t*_(17)_ = −9.16, *p* = 5.53 × 10^−8^; ketamine: *t*_(17)_ = −4.43, *p* = 0.00037, based on a one-sample t-test weighted by standard error of the RTO fits, all *p* values uncorrected). Meanwhile, antiepileptics had the opposite effect of increasing local coupling (tiagabine: *t*_(14)_ = 9.42, *p* = 1.95 × 10^−7^; perampanel: *t*_(18)_ = 2.10, *p* = 0.0498, all *p* values uncorrected). Topographic analyses further revealed that the increase or reduction of strong weights is not region-specific but spatially generalized (Fig. 2f).

Together, these results reveal that psychedelics consistently attenuate the magnitude of strong positive local couplings in the brain globally (Fig. 2e). From spin-glass theory [26], weakened weights reduce tensions in the network, thereby lowering the average energy of states. The attenuation of strong positive weights therefore provides a mechanism for the flattening of the energy landscape under the influence of psychedelics (see Supplementary Note 2). Conversely, antiepileptics had the effect of amplifying these weights, congruently leading to a steepened energy landscape.

As for the remaining, non-tail weights, which we termed the bulk, we found only a very weak linear relationship between *J*_*drug*_ and *J*_*ctrl*_ (median adjusted *R*^2^ = 0.094), precluding a gain-like effect. Instead, we observed that the mean of the bulk weights *µ*_*bulk*_ sometimes shifted from the control to the active drug session, but this was not consistent across psychedelics, with only LSD showing a strong increase (*t*_(18)_ = 5.85, *p* = 1.58 × 10^−5^, uncorrected, *d* = 1.05; see 8 for full results). As we will see in a later section, these mean shifts become more meaningful when taking into account the distance to the phase transition, in that they help to maintain near-critical dynamics.

## The edge of ergodicity

In the ELF hypothesis, the energy landscape is a mechanism by which the brain constrains its own repertoire of states—and through this, its cognition and behaviour—in order to stay within adaptive bounds. In this way, the energy landscape can be viewed as establishing the prior distribution within a Bayesian world model [41, 42] (see Supplementary Note 1). If, however, the energy landscape is too steep, and the brain state repertoire therefore too constrained, the brain loses its ability to explore new brain states or adapt to changing environments. This is equivalent to having excessively strong priors, i.e., underfitting. In this case, psychedelics’ landscape-flattening effect may rescue the brain from its own cognitive entrenchment. But evidently, a completely flat energy landscape is no more desirable, equivalent to doing away with priors altogether. Mental states would then wander unboundedly, potentially entering maladaptive cognitive territory. What, then, is the optimal middle ground between an overly permissive and a dogmatic level of steepness of the energy landscape?

The spin-glass model presents a natural answer to this question in its critical points. These are the points at which, under an incremental change in the mean or the standard deviation of the coupling distribution, the system suddenly bifurcates into a qualitatively new regime of behaviour [26, 43]. These same points are also where the freedom of the system to wander through all of its states given enough time—its *ergodicity* —is on the verge of breaking down. In other words, the critical points of the spin-glass model are where the energy landscape is maximally steep while still allowing the system to surmount its highest barriers and reach any part. In the rolling ball analogy, this is where the depth of the valleys and the “jitteriness” of the ball are finely balanced. If the valleys are made any deeper, the system becomes too orderly, permanently trapped and cut off from the wider landscape; this is called *broken ergodicity* [26]. Conversely, starting at a critical point and moving in the other direction into the disordered regime, noise becomes increasingly dominant and the energy landscape increasingly irrelevant in determining the system state [26]. The critical points of the spin-glass model may therefore present the optimal operating regime for brain dynamics, balancing exploitation of adaptive brain states with the exploration of new ones [34, 35]. We therefore hypothesized that the healthy brain normally operates in the vicinity of these critical points, at the edge of ergodicity, and that psychedelics shift brain dynamics away from them and into the ergodic, disordered regime.

In order to situate brain dynamics with respect to the critical points of the spin-glass model, we first inferred the phase space around each participant’s baseline (drug-free) model **h, J** —that is, the space of models similar to **h, J** but with slightly adjusted parameters, with every dimension corresponding to a different parameter. Specifically, following the movement of the data, we explored the two-dimensional slice of phase space, or phase diagram, that is swept out by the parameters we previously found to be modified by psychedelics, namely *µ*_*bulk*_ and *G*_*ht*_. To do so, we incremented *µ*_*bulk*_ and *G*_*ht*_ through a range of values around the empirical model values, and for each surrogate model, we calculated the minimal set of theoretically-informed observables that can distinguish between all three phases [44] (see Phase diagram construction). This procedure yielded an individualized phase diagram for each baseline recording. We found that these diagrams contained the same critical transitions as the well established Sherrington-Kirkpatrick (SK) diagram [45], separating the same three phases (Fig. 3a). Using the nomenclature of statistical mechanics, these phases are the disordered P phase, where the energy landscape is weak; the ordered F phase, where the energy landscape is dominant but trivially organized into two deep wells of full homogeneity; and the SG phase, where ‘frozen disorder’ gives rise to a steep, complex energy landscapes with a rich multitude of peaks and valleys [26, 43, 45].

**Fig. 3.**
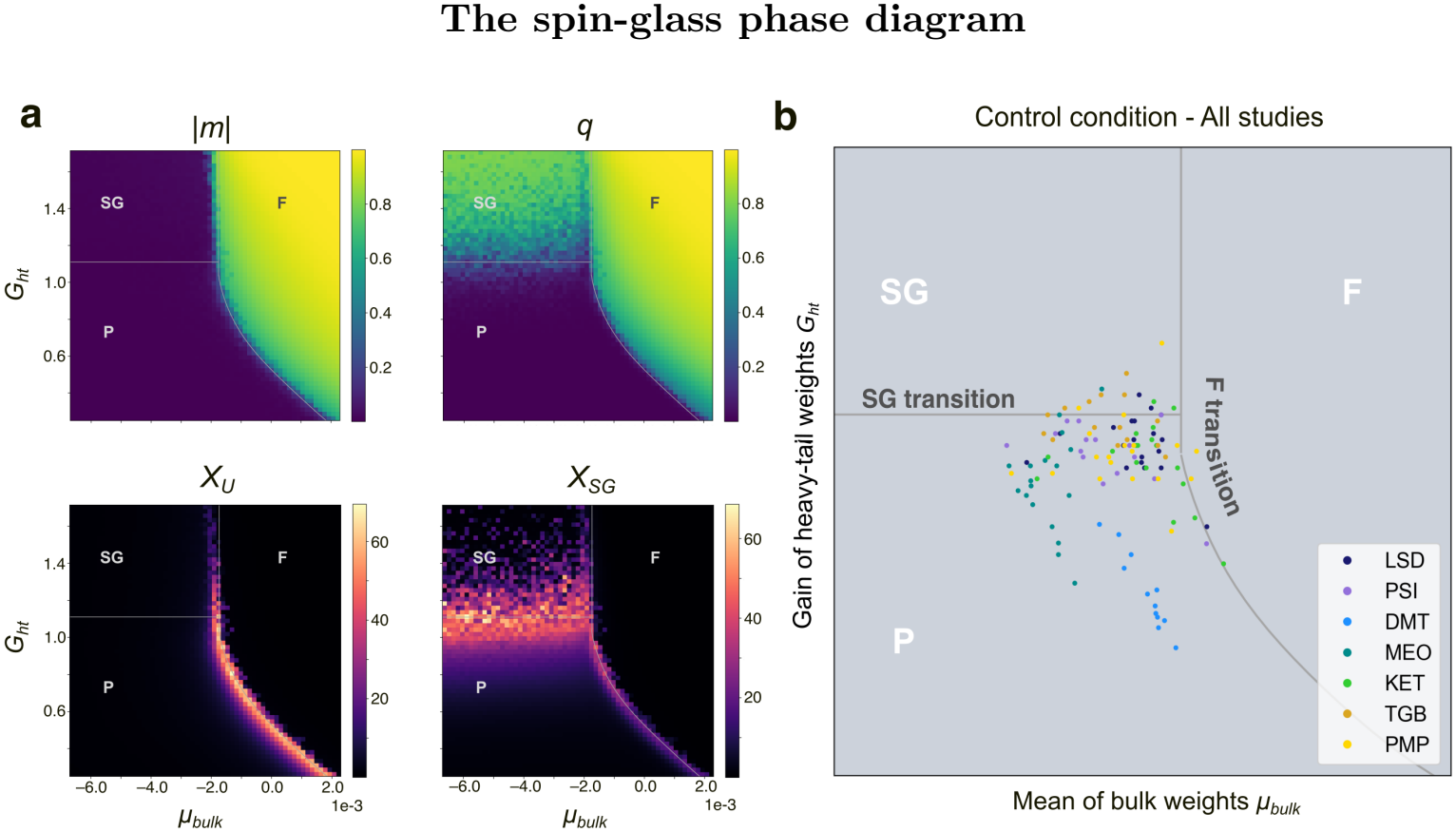
**a**, Phase diagrams for a representative participant, expressed in terms of different statistical mechanical observables. The parameter |*m*| (top left) measures the degree of aligned activation between nodes (i.e., all high-firing or all low-firing). When the mean coupling *µ*_*bulk*_ is high, |*m*| goes to 1 and the system “freezes over”; this is the F phase. The parameter *q* (top right) measures the overall persistence of nodal activation states through time, regardless of alignment. Thus it is sensitive to F-like frozen order as well as the “frozen disorder” that is characteristic of the SG phase. In the fully disordered P phase, |*m*| = *q* = 0. The observables *χ*_*U*_ (bottom left) and *χ*_*SG*_ (bottom right) measure the sensitivity of the system to inputs, which is maximized only at critical transitions. The strong peaks of *χ*_*U*_ and *χ*_*SG*_ corroborate the critical nature of the F and SG transitions, respectively. **b**, Dynamical operating points of the baseline (control) recordings of each participant across all seven studies were plotted together within a common phase diagram (see Distances to criticality and 8). The phase diagrams of all participants shared roughly the same shape; the one shown is from a representative participant. Control (baseline) operating points clustered around the intersection of the F and SG transitions, mostly in the P phase. Variations in the locations of the subclusters of each dataset are likely due to remanent subsampling scaling effects and data length variations, with DMT recordings notably having the fewest channels (see Table S2). We therefore stress that for phase diagram analyses, comparisons between conditions (control versus drug) are more reliable than comparisons between drugs. KET ketamine, MEO 5-MeO-DMT, PMP perampanel, PSI psilocybin, TGB tiagabine.

As hypothesized, these critical transitions always occurred very close to the drug-free operating point (Fig. 3b), indicating that healthy, drug-free brains tend to approach the edge of ergodicity. In the world-model interpretation of the energy landscape, the edge-of-ergodicity regime supports priors that are maximally strong while avoiding a ‘dogmatic’ entrenchment. Participants remained close to intersection the three phases, but mostly fell in the P phase (87%), and sometimes in the SG phase (13%), with a significant bias for the former (*t*_(116)_ = −9.93, *p* = 3.83 × 10^−17^, using a one-sampled t-test). The absence of points in the F phase is expected, as this is a low-entropy, frozen regime favouring homogeneous high- or low-firing.

## Psychedelics and spin-glass criticality

Having mapped the phase space in terms of *G*_*ht*_ and *µ*_*bulk*_, we were then able to use each participant’s individual *G*_*ht*_ and *µ*_*bulk*_ values to plot the operating points of their active drug condition directly within their respective phase diagrams (Fig. 4a-g). We then measured the distances of each operating point to each critical transition (see Distances to criticality).

**Fig. 4.**
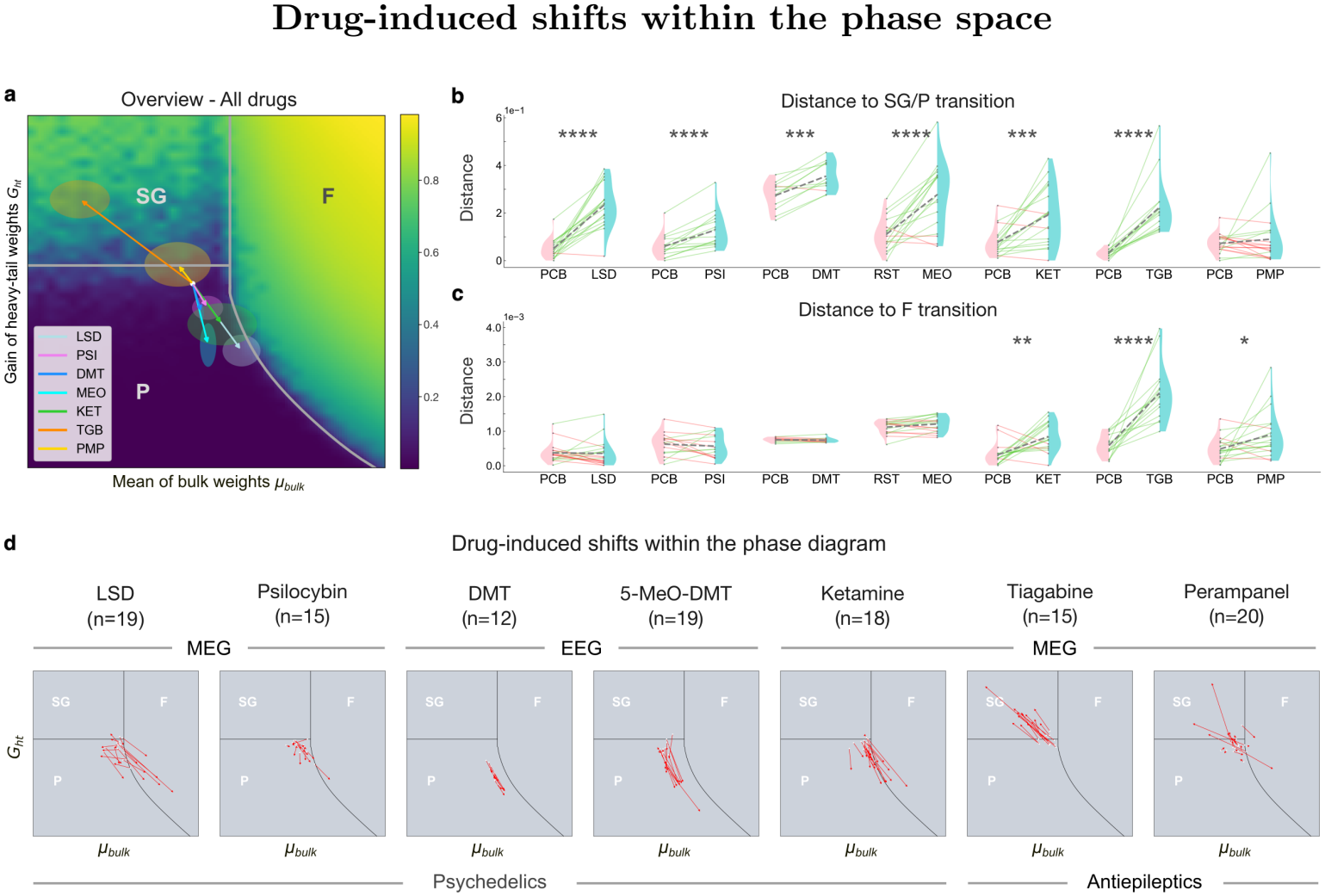
Shifts of the dynamical operating points with respect to the F and SG transitions. **a** Overview of drug-induced shifts. Group mean shifts (arrowheads) across all participants for each dataset are shown together with a common origin (white dot), which was placed at the mean position of all control operating points. The semi-transparent coloured bubbles around each arrowhead represent the standard deviation of the group shift. The phase diagram is expressed in terms of the observable *q* to bring out the three phases. All psychedelic-induced mean shifts shared in a common downward direction that was altogether different from the antiepileptics. **b-c** Violin plots showing distances to the SG transition (**b**) and the F transition (**c**), for each control and drug condition. Green (red) lines indicate positive (negative) changes from control to drug condition, and the heavy black dotted line shows the mean change. **d** Phase diagrams showing participants’ individual drug-induced shifts. Each white dot and corresponding red arrowhead marks the control- and drug-condition operating points of each participant, respectively. As in Fig. 3b, participants were combined together in a same phase diagram (see Distances to criticality). KET ketamine, MEO 5-MeO-DMT, PCB placebo, PMP perampanel, PSI psilocybin, RST quiet rest, TGB tiagabine. \**p* < 0.05, \*\**p* < 0.01, \*\*\**p* < 0.001, \*\*\*\**p* < 0.0001, uncorrected.

We first considered the distance to the critical transition between the ergodic P phase and the non-ergodic SG phase, hereafter the SG transition. As hinted by the previous *G*_*ht*_ results, we found that brain dynamics under the influence of psychedelics markedly shifted away from the SG transition (LSD: *t*_(18)_ = 8.02, *p* = 2.36 × 10^−7^, *d* = 2.57; psilocybin: *t*_(14)_ = 5.75, *p* = 5.05 × 10^−5^, *d* = 1.07; DMT: *t*_(11)_ = 5.27, *p* = 0.000264, *d* = 1.39; 5-MeO-DMT: *t*_(17)_ = 5.45, *p* = 4.24 × 10^−5^, *d* = 1.57; ketamine: *t*_(17)_ = 4.02, *p* = 0.000895, *d* = 1.21, all *p* values uncorrected) and downward in the phase diagram (see Supplementary Results). In contrast, the antiepileptics showed quite different behaviour: tiagabine also shifted points away from the SG transition (*t*_(14)_ = 6.17, *p* = 2.45 × 10^−5^, uncorrected, *d* = 2.27) but in the opposite direction, upwards into the SG phase, while perampanel showed no significant movement with respect to this transition (*p >* 0.05).

Next, we measured the distance to the combined F/P and F/SG transition (hereafter: the F transition). Here, psychedelic drugs mostly maintained operating points close to criticality, meaning that the previously observed increases in *µ*_*bulk*_ effectively tracked the F transition as it swoops towards the right in the phase diagram (see Fig. 4a-d). Only ketamine showed a deviation from this trend: while some participants moved left and others right, absolute distance to criticality was widened overall (*t*_(17)_ = 3.52, *p* = 0.00263, uncorrected, *d* = 1.45). Surrogate analyses showed that this distancing from criticality is explainable by random shifts with respect to the F transition, rather than by specifically “anti-critical” shifts (see Surrogate tests of directionality). Meanwhile, tiagabine shifted operating points strongly to the left, away from the F transition (*t*_(14)_ = 6.23, *p* = 2.19 × 10^−5^, uncorrected, *d* = 2.49), while perampanel showed only a weak distancing from criticality (*t*_(18)_ = 2.27, *p* = 0.0354, uncorrected, *d* = 0.796) that was again explainable by random shifts according to surrogate analyses (see Surrogate tests of directionality).

Together, these results present a fuller picture of the mechanism at work in psychedelics (Fig. 4h). By attenuating strong positive neural couplings, psychedelics shift dynamics away from the SG/P edge of ergodicity and into the ergodic P phase, as we hypothesized. At the same time, psychedelics also increase the mean of weak weights, which has the effect of maintaining the distance to the F transition, although the extent of this maintenance is drug-specific.

## The mind-manifesting regime

One last feature of the spin-glass phase diagram may turn out to be particularly insightful for understanding the psychedelic state. While the critical SG transition marks the point where the system’s energy landscape maximally constrains dynamics without these dynamics becoming trapped in local minima, it does not for that matter represent the point where the full topography of the landscape is maximally expressed in the dynamics. By the time the system reaches the edge of ergodicity breaking, many of the degrees of freedom in the system, while not yet fully frozen, have nonetheless become highly entangled in the mesh of disordered bonds, making them difficult to dislodge. We may say that the system largely “congeals” before it freezes. Therefore, systems close to the SG transition are largely confined to a local region of their energy landscape, with large leaps to other regions remaining possible, but rare. At the other extreme, systems deep in the P phase mostly ignore their energy landscape altogether. The middle ground is where the system retains enough flexibility (specifically, enough entropy) to easily overcome the highest energy barriers, without these barriers having been mostly eroded away to irrelevance.

In the phase diagram, this middle regime is situated some distance below the SG phase, and manifests as a broad peak in the energy variance *C* (also known as the specific heat) [26, 46, 47]. This quantity, which indicates the range of empirical energies actually visited by the system (i.e., the variance of heights actually attained in the energy landscape), should not be confused with the standard deviation of the sample energies *σ*_*E*_ (Fig. 1a), which describes the steepness of the energy landscape itself and includes states that may rarely (if ever) be visited by the brain. If we examine the phase diagrams in terms of *C* (Fig. 5a), we notice that this broad peak in *C* covers precisely the region where psychedelics tend to relocate dynamics, suggesting that psychedelics may trade off the edge of ergodicity for this high-*C*, landscape-manifesting regime. Applied to the brain, this regime would allow a maximally broad exploration of the space of possible thoughts, perceptions and behaviours while still remaining anchored in the world model enforced by the energy landscape.

**Fig. 5.**
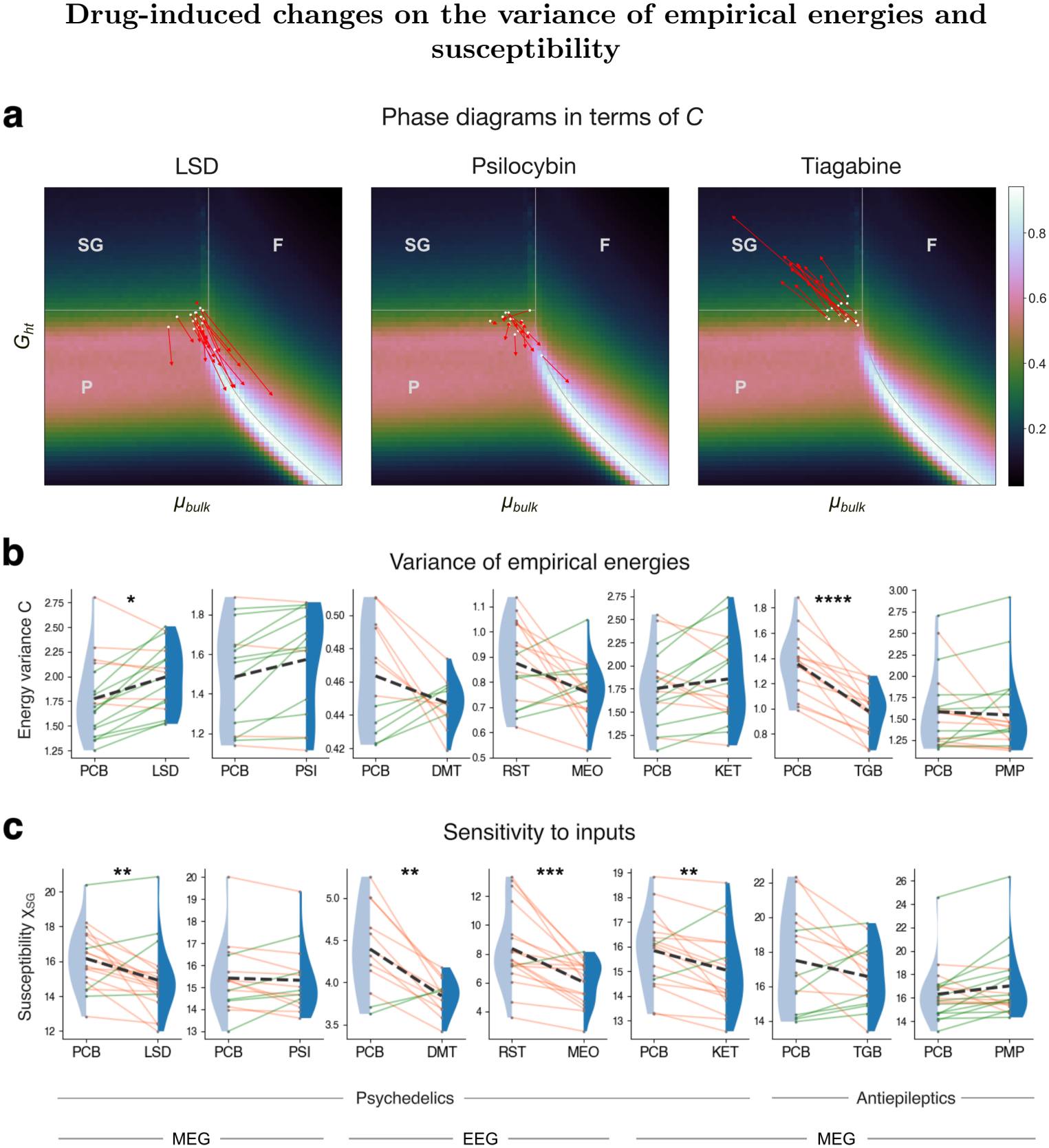
**a** Expressing the phase diagrams from Fig. 4 in terms of *C*, we see that, while *C* is maximized at the F transition (the whitish streak), the secondary peak in *C* (the pink horizontal band), belonging to the SG transition, is offset and smeared into the P phase. This is a well-known finite-size effect [43, 48]. The action of LSD appears to shift operating points into this high-*C* regime, while tiagabine shifts away from it. When *C* is high, the evolving brain state is maximally exploring the topography of the energy landscape. Closer to the SG transition, the brain state progressively gets mired in tension between conflicting couplings and loses its flexibility, and further in the P phase, the brain state increasingly ignores the landscape topography altogether. **b** Measuring *C* directly from the data, *C* was significantly increased for LSD and showed an upward trend for psilocybin. Meanwhile, tiagabine showed a strong decrease in *C*. **c** The spin-glass susceptibility *χ*_*SG*_ marks the SG transition. A brain with high *χ*_*SG*_ is highly sensitive to inputs that are aligned with its local energy landscape. Measuring *χ*_*SG*_ again from the data, we found it to be significantly decreased for all psychedelics except psilocybin. \**p* < 0.05, corrected, \*\**p* < 0.01, uncorrected, \*\*\**p* < 0.001, uncorrected, \*\*\*\**p* < 0.0001, corrected.

We estimated *C* for each recording (Fig. 5b) by calculating the variance of the energies of the states visited by the brain during recordings, using the Ising energy equation parametrized by the inferred parameters {**h, J**} (see Specific heat and susceptibility). As these were post-hoc hypotheses, we applied familywise correction for multiple comparisons (*n* = 7 comparisons). Among the psychedelics, we found *C* to be significantly increased only under LSD (*t*_(18)_ = 3.34, *P* = 0.0272, corrected, *d* = 0.618, after removing one outlier *>* 100 standard deviations above the mean), with psilocybin showing a trend in the same direction (*t*_(14)_ = 2.86, *P* = 0.0882, corrected, *d* = 0.338). Meanwhile, tiagabine showed a strong decrease in *C* (*t*_(14)_ = −7.21, *P* = 3.15 × 10^−5^, corrected, *d* = −1.77), but not perampanel. The increases in *C* observed for LSD and (to a lesser extent) psilocybin support our phase diagram results in suggesting that, in shifting brain dynamics away from the edge of ergodicity, psychedelics bring dynamics into the high-*C* region of the P phase, where the full topography of the energy landscape is most manifest in brain dynamics. Interestingly, insofar as the brain’s energy landscape, as a world model, could be seen as an instantiation of what is informally called the “mind”, then these findings corroborate the intuition behind the etymology of “psychedelic” as “mind-manifesting”.

This shift, however, comes at the cost of computational properties that are maximized exactly at SG criticality. Prominent among these is the spin-glass susceptibility *χ*_*SG*_ (see Fig. 3a, bottom right), which measures the system’s sensitivity to inputs. Importantly, this sensitivity is not to all inputs, but rather to those inputs that are aligned with the valleys of the energy landscape. For the brain, this regime is therefore ideal for high reactivity to a restricted set of important stimuli—a form of exploitation of certain cognitive and behavioural programs at the cost of the exploration of new ones. Measuring *χ*_*SG*_ directly from the data (see Specific heat and susceptibility), we found it to be reduced for four out of the five psychedelics (LSD: *t*_18_ = −2.98, *p* = 0.00806, *d* = −0.668; DMT: *t*_(11)_ = −4.09, *p* = 0.00180, *d* = −1.45; 5-MeO-DMT: *t*_(17)_ = −4.65, *p* = 0.000231, *d* = −1.07; ketamine: *t*_18_ = −3.03, *p* = 0.00756, *d* = −0.508, all *p* values uncorrected; Fig. 5c). No change in *χ*_*SG*_ was observed for psilocybin, tiagabine or perampanel (*p >* 0.05).

## Relation to subjective report

As a final exploratory analysis, we tested whether spin-glass parameters can predict subjective experience as quantified by self-report questionnaires. Subjective data from the 11-dimensional Altered States of Consciousness (11d-ASC) questionnaire [49] were available for the LSD, ketamine and DMT datasets (Fig. 6d). Combining these datasets (*n* = 49), we applied multilinear regression (MR) models to predict each of the 11 ASC dimensions from previously measured spin-glass parameters, namely the distances to the SG (*D*_*SG*_) and F (*D*_*F*_) transitions, the changes (Δ) in these distances from placebo to drug conditions, and the placebo-to-drug percent change in specific heat (Δ*C*) and spin-glass susceptibility (Δ*χ*_*SG*_). Percent change was chosen in these cases in order to normalize *C* and *χ*_*SG*_ across datasets with differing numbers of sensors. The MR models significantly predicted Spiritual, Simple imagery and Blissful dimensions (Fig. 6a), with only the Spiritual dimension surviving family-wise error-rate (FWER) correction (*R*^2^ = 0.364, *P* = 0.033, corrected). The Spiritual dimension comprises ratings about “awe” and “connection to a higher power” [49]. Dominance analysis (Fig. 6b) and Pearson’s correlations (Fig. 6c) identified *D*_*SG*_ as the greatest predictor of the spiritual dimension (*R*^2^ = 0.225), with a moderate positive correlation (*r* = 0.433, *P* = 0.0207, corrected, Fig. 6e). Within individual datasets, this effect was only trending in the same direction for ketamine (*t* = 0.42, *p* = 0.077, uncorrected) and absent for LSD and DMT, indicating that this effect is driven mainly by between-drug differences. Recordings with a high Spiritual score were mainly concentrated in the deep P phase (Fig. 6f), where the energy landscape is expected to be flattest.

**Fig. 6.**
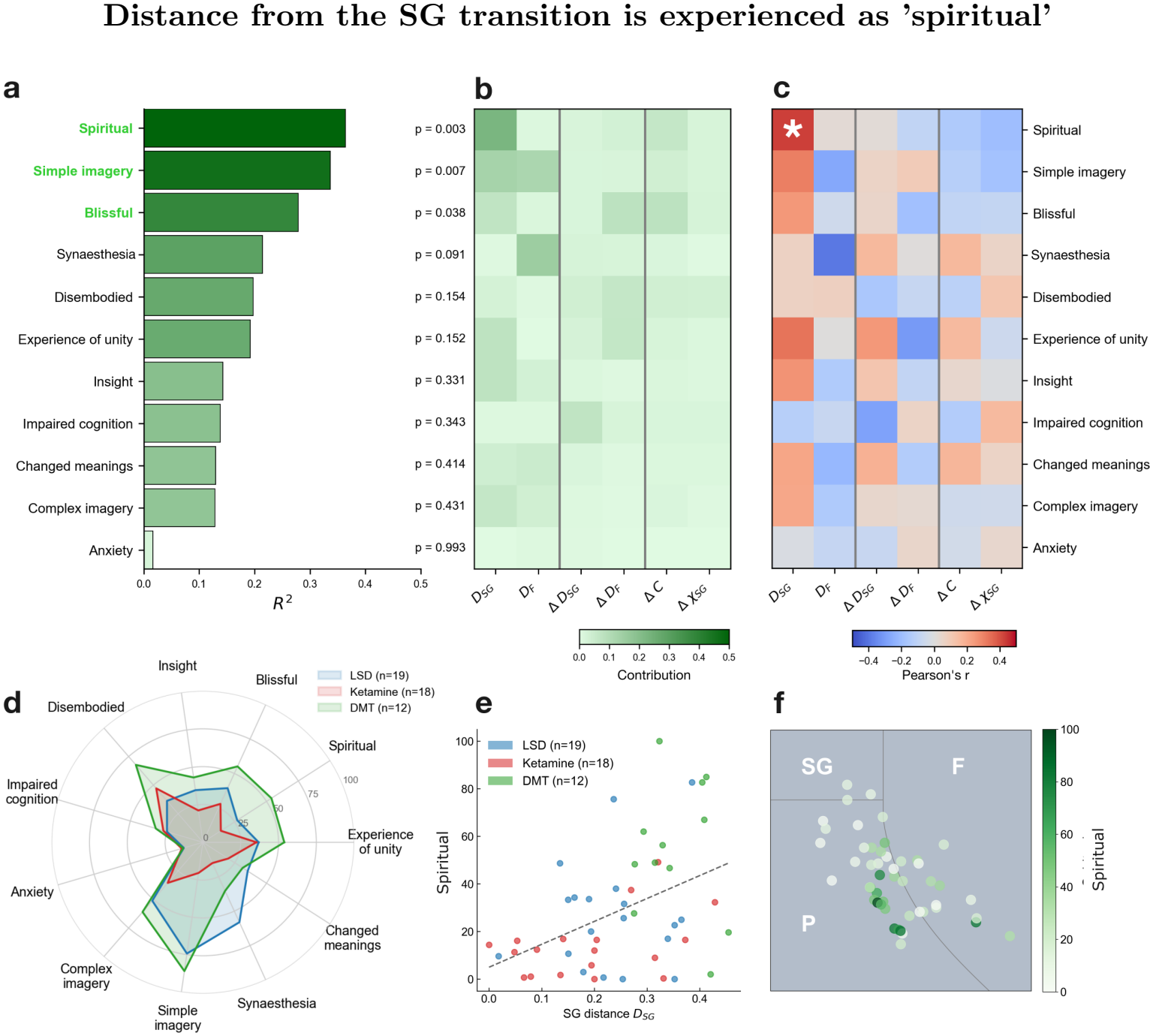
**a** Multilinear regression models predicting subjective ASC dimensions from spin-glass parameters, across LSD, ketamine and DMT datasets. Displayed for each model are the full-model *R*^2^ values and associated permutation *p*-values (10,000 permutations). **b** Dominance analysis for each model, where the green colour indicates the *R*^2^ contribution of each predictor (summing to the full model’s *R*^2^). **c** Correlation matrix between the spin-glass parameters and the ASC dimensions, with the asterisk marking statistical significance after FWER correction. **d** Radar plot of the average scores for each ASC dimension, by drug. **e** Correlation between *D*_*SG*_ and the ASC Spiritual dimension, colour-coded by drug. The black dotted line is the linear least-squares fit across all three drug datasets. **f** Phase diagram showing the ASC Spiritual score as a function of distance to SG and F transitions, where each point is an individual participant from the LSD, ketamine and DMT studies. \**p* < 0.05, corrected.

Further inspection of the correlation matrix reveals a consistent trend of positive correlations between *D*_*SG*_ and several ASC dimensions, notably Experience of unity (*r* = 0.335) and Insightful (*r* = 0.264), though these were non-significant after FWER correction (*P >* 0.05). Interestingly, the only dimensions not positively correlated with *D*_*SG*_ were Impaired cognition and Anxiety, both of which are less associated with the psychedelic state (Fig. 6d). Of the other spin-glass parameters, only *D*_*F*_ showed some consistent relationship with ASC dimensions, whereby a smaller distance was generally associated with higher scores. Notably, the correlation between *D*_*F*_ and Synaesthesia approached significance after FWER correction (*r* = −0.398, *P* = 0.0506, corrected).

## Discussion

We have shown evidence across five psychedelic drugs that the flattening of the energy landscape arising from spin-glass-like interactions within the brain is a unifying principle of psychedelic action, in accordance with the ELF hypothesis. This principle provides a strong explanatory mechanism for the transdiagnostic therapeutic efficacy of psychedelics. By temporarily eroding away the high-energy barriers that otherwise trap brain state trajectories within potentially maladaptive local minima, psychedelics may offer a window of time where the mind can escape its cognitive ‘ruts’ and explore new ways of thinking and perceiving. Key to the persistence of the therapeutic effect is that, according to this model, the brain will largely remain within the new, potentially more adaptive energetic minimum it has found when the psychedelic compound is metabolized and the energy barriers rise back up again—though it will remain for future longitudinal analyses to test this prediction.

The energy landscape we have examined is an inherent attribute of the spin-glass model. Spin-glass models of neural networks have a rich history in neuroscience [32, 36, 44, 50–52] and artificial intelligence (AI) [53–55], and benefit from superlative parsimony [32, 33] and robustness to the details of the modelled system [26, 35, 56]. By situating the drug-free and drug-induced dynamics within our data-guided fine-tuning of the canonical spin-glass phase diagram [45], we obtained an explanation of psychedelic-mediated energy landscape flattening in terms of a shift of the dynamics away from the critical SG transition and into the disordered P phase. This association between the distance to the SG transition and the psychedelic quality of a drug-induced state was corroborated by widespread positive correlations between the SG distance and self-reported subjective experience scales such as “Spiritual experience”, “Experience of unity” and “Insightfulness”. Phase diagram analyses further showed that drug-free brain dynamics hover around the edge of ergodicity (a transition closely related to the edge of chaos [57]) where the brain’s energy landscape, which may act as the set of priors in a world model, is maximally constraining without creating insurmountable energy barriers that entrench model inferences within rigid beliefs. Interestingly, this is similar to the balancing of efficient coding and generalization observed in mouse visual cortex [58], later linked to the edge of chaos [59], and more generally to the optimal balance of exploration and exploitation.

From these results, it would appear as if psychedelics deviate from a computational optimum by shifting away from the edge of ergodicity. However, the picture is complicated by the smeared nature of the SG transition, which ultimately arises due to the finite size of the brain [46, 48]. A consequence of this smearing, potentially insightful as to the nature of the psychedelic state, is that the phase-space region of maximal expression of the full topography of the energy landscape—and therefore, maximal sensitivity to the full set of latent priors—is offset from the critical edge of ergodicity. Our results showed that psychedelics, especially LSD and psilocybin, tend to shift dynamics precisely into this region of maximal topographical expression. The therapeutically important nuance here is that, rather than simply dissolving the mind’s priors or beliefs, psychedelics instead appear to loosen them just enough so that they can be more broadly explored. In this way, alternative beliefs, perceptions and interpretations can be considered without losing touch with the ordering conceptual framework of the sober mind. In addition, this regime’s increased occupancy of high-energy states, which are otherwise too dissonant or contradictory to entertain, may help to overcome black-and-white thinking — an effect resonant with the phenomenology of experiencing mystical-like ‘paradoxicality’ states of consciousness [60]. These benefits however come at the cost of a reduced sensitivity to potentially important environmental stimuli [61], as evidenced by the reduction of the spin-glass susceptibility *χ*_*SG*_ by psychedelics.

Interestingly, this reduction in *χ*_*SG*_ was especially strong for 5-MeO-DMT, which may explain the reduced propensity for large brain state transitions under this drug that was observed in previous work [25]: though the spin-glass energy landscape is flattened, the reduced correlations implied by a diminished *χ*_*SG*_ result in a degraded ability to recruit large numbers of neurons during brain state transitions, making such transitions less likely. Meanwhile, the reduced steepness of the landscape is expected to facilitate small-scale brain state transitions—an effect which was also evinced in the same work [25].

In addition to presenting a mechanism for the therapeutic property of psychedelic drugs, ELF may also explain the increased sensitivity to context (“set and setting”) observed under psychedelics [62]. The energy landscape constrains not only endogenous (spontaneous) brain activity, but also exogenous (input- or context-driven) activity, by diverting and canalizing an input pattern much like a mountain diverts and canalizes a raindrop. By reducing this canalization of inputs, psychedelics may allow environmental context to more precisely direct the course of ongoing brain dynamics.

To verify that the observed effects were specifically due to the psychedelic nature of the drugs, we repeated the analyses on two non-psychedelic, antiepileptic drug MEG datasets recorded at the same centre as the psychedelic MEG datasets. Rather than simply showing no flattening, both drugs showed an opposite steepening of the energy landscape. This effect was especially strong for tiagabine, a *γ*-aminobutyric acid (GABA) reuptake inhibitor. Concordantly, tiagabine drove operating points far into the SG phase, a regime characterized by highly jagged energy landscapes. We may speculate that the increased GABA levels induced by these drugs tilted excitation-inhibition balance towards greater inhibition (lower *µ*_*bulk*_), while also boosting the strength inter-regional (anti-)coupling (greater *G*_*ht*_). Interestingly, lethargy and unresponsiveness are among the most commonly reported symptoms of tiagabine overdose [63], consistent with being trapped within a deep, narrow well of the brain’s energy landscape.

While psychedelics shifted dynamics away from the SG transition, they largely maintained dynamics at equal distance to the F transition—the other critical transition of the spin-glass phase diagram. The F transition is itself closely tied to avalanche criticality [56, 64], and proximity to this type of criticality imparts many computational benefits [34, 35, 65**?**, 66]. The maintenance of F criticality from the drug-free state to the acute psychedelic state may thus explain the preserved capacity for complex information processing under psychedelics [67, 68]. To this point, we observed a shift away from F criticality under the antiepileptic drug tiagabine, and antiepileptic drugs are known to have adverse effects on cognition even at normal doses [69, 70]. This movement away from the ostensibly seizure-like F phase [71] is also consistent with the antiepileptic nature of the drug, although perampanel, the other antiepileptic drug we tested, did not show this shift, perhaps due to the different pharmacology of this drug (blocking glutamate). Among the psychedelics, ketamine deviated from the overall trend, pushing dynamics away from the F transition, which may relate to the unique dissociative aspect of this drug, as well as its anaesthetic properties at higher doses. We note the seemingly odd result that ketamine, and to a lesser extent LSD and other drugs, relocated some working points to the seizure-like F phase. However, the true distances to criticality in the brain are predicted to be much smaller than what we show due to subsampling (see Subsampling scaling correction) and coarse-graining effects [43]. Keeping this in mind, we conjecture that in these cases, the points were still near enough to the F transition to prevent pathological synchronization. Interestingly, there have been documented cases of psychedelic-induced seizures [72, 73].

With regard to the broader neuroimaging literature on psychedelics, our finding of attenuated local couplings (reduced *G*_*ht*_) is consistent with reports that psychedelics desynchronize the brain [11], reduce spectral power [12–14, 74], increase signal diversity [14, 16] and decrease within-network functional connectivity (FC) [13, 17, 18, 75–77]. In addition, our observation of a psychedelic-induced shift of brain dynamics towards the P phase is consistent with a previous LSD study [51]. Meanwhile, generally reported increases in between-network and global FC under psychedelics [13, 17, 18, 75, 77, 78] concord with our own observations of a shift of spatially distal weights towards more positive couplings (increased *µ*_*bulk*_).

Taken together, these results join past work [29, 44, 51] in corroborating the spin-glass phase space as a low-dimensional living space for brain dynamics. In contrast with low-dimensional spaces derived from purely data-driven approaches such as principal component analysis, the spin-glass phase space arises from a mechanistic model, one that is simple and yet captures essential features of the brain – modelling neurons and neuronal ensembles, their positive and negative couplings, and the global parameters characterizing the distribution of these couplings. Central to this paper is the proposition that these elements are sufficient to model the brain well enough to understand many aspects of its emergent behaviour, particularly those aspects that are modified in altered states of consciousness. This bold claim is supported by the phenomenon of universality, well known in statistical mechanics, whereby the dynamics of vast swaths of complicated systems, from the quasi-infinite space of all possible systems, converge, at large scales, to only a few simple dynamical motifs, such as the spin-glass model [26, 43, 79].

In sum, the direct, explanatory link we have drawn between neuronal dynamics and cognition, by way of the spin-glass model and its energy landscape applied to noninvasive recordings in humans, presents a unique window into the workings of brains and minds in typical and altered states. We hope this framework will facilitate the development of models, treatments and best practices destined to improve psychological health and well-being.

## Methods

### Ethical statement

For the LSD, psilocybin, ketamine, tiagabine and perampanel studies, participant data was collected at the Cardiff University Brain Research Imaging Centre in Wales, United Kingdom. Ethical approval was obtained for data collection according to the guidelines of the Ethics Board of the United Kingdom National Health Service and the Ethics Board of the Cardiff University School of Psychology. The DMT study was conducted at the National Institute of Health Research (NIHR) Imperial Clinical Research Facility (CRF) in London, United Kingdom, and was approved by the National Research Ethics (NRES) Committee London – Brent and the Health Research Authority. The 5-MeO-DMT data was collected at the Tandava Retreat Centre, and ethical approval was obtained from the University College London (UCL) Research Ethics Committee. All studies were carried out in accordance with the revised Declaration of Helsinki (2000). All participants across the seven studies provided written informed consent.

### Description of data sources

Resting-state recordings from five MEG studies (LSD: [13], psilocybin: [12], ketamine: [80], tiagabine: [81] and perampanel: [82]) and two EEG studies (DMT: [14], 5-MeO-DMT [25] were re-analyzed for this study. We refer the reader to these papers for detailed descriptions of the participants and data collection procedure. Key features of each study are listed in Table S3, including sample size, drug dosage and recording conditions. All whole-head MEG recordings were made using a CTF 275-channel radial gradiometer system (1200 Hz sampling rate, bandpassed at 0–300 Hz). For the DMT study, a 32-channel Brainproducts EEG system (EasycapMR 32) was used (1000 Hz sampling rate, bandpassed at 0.1-450Hz), and for the 5-MeO-DMT study, the EEG system was a saline-based 64-channel ANT Neuro Waveguard Net connected to an NA-261 EEG amplifier (500 Hz sampling rate).

### MEG and EEG preprocessing

M/EEG data were linearly detrended and bandpass-filtered between 1 and 45 Hz (FIR 1, order = 3, Hamming window). Independent component analysis (ICA) was performed with 32 (DMT), 40 (5-MeO-DMT) or 50 components (MEG studies), and components deemed to be dominated by physiological artefacts (eye blinks, cardiac or muscle activity) or equipment noise were excluded from sensor signal reconstruction. For each dataset, comparable numbers of components were excluded per condition (Table S2). Additional signal artefacts were visually identified and spliced out. Recording lengths were chosen to maximize non-artefacted signal retention while standardizing data lengths across participants for each dataset. Where several trials existed for a same condition, these were concatenated before truncation.

To obtain data suitable for modelling as a spin glass with binary-state nodes, we binarized the preprocessed M/EEG time series around the sensor-wise median, so that values above the median were assigned +1 and values below the median −1. Binarization of the unimodally distributed, continuous-valued M/EEG signal may seem unwarranted; however, binarization of similarly unimodal and continuous fMRI signal has been shown to outperform methods relying on continuous signals for inferring anatomical connectivity by spin-glass model inference [83], and using ternary quantization, rather than binary, did not improve performance [83]. In order to reduce computational load, we downsampled the data to ∼ 100 Hz by applying a form of block renormalization [84], whereby we took the sum of the binary (−1 or +1) values within each consecutive 10 ms block, and the block was then assigned a value of +1 if the sum was positive, or −1 is if it was negative. To avoid zero-sums in the 1200 Hz and 1000 Hz recordings, we made the block size one sample longer (e.g. 13 samples instead of 12 for 1200 Hz, yielding a final coarse-graining frequency of 92.31 Hz). This coarse-grained signal was used to fit the spin-glass model. One participant from the 5-MeO-DMT dataset was excluded for poor data quality.

### Spin glass model

The spin-glass model can be applied to any system composed *N* elements that are correlated to some extent. The specific version of the model we use here, based on the SK model, has all-to-all connections between binary-valued nodes, which we call *spins*, i.e., each spin *S*_*i*_ has a value *S*_*i*_ ∈ {−1, +1} at any given time. Other quantization schemes are possible, but do not necessarily increase the accuracy of the model [85]. Moreover, the *universality* of the spin-glass model means that many more complicated models will, at scale, converge onto the behaviour of the simpler model [79]. Together, the total vector of spins *S*_*i*_ at any given time is the spin state **S**. The spin-glass model is a statistical model, rather than dynamical, meaning that it describes the probability of observing arbitrary states of the system at any one time. It predicts this probability based on two parameters: the expected value (or mean) of the spins **h**, where **h** is a vector of length *N* with an entry for each spin, and the interaction matrix **J**, which is a *N* × *N* matrix where each entry is the coupling between spins *i* and *j*, and where *J*_*i*=*j*_ = 0, meaning that there are no self-connections. Importantly, **J** is symmetric, i.e., with undirected couplings between spins. In this way, **J** is similar to a functional connectivity. The symmetry of **J** makes the spin-glass model an equilibrium model. Equilibrium systems are systems that, in the absence of external input, will eventually settle into a static equilibrium state – although in the case of spin glasses in the low-temperature phase, the breaking of ergodicity entails that the equilibrium is only reached after very long timescales [26, 86].

Together, the means in **h** and the couplings in **J** constrain the likelihood of observing any given state of the system, with states that are at odds with these means and couplings being less likely to occur. Such “dissonant” states are said to have high *energy*. Here, energy is a mathematical abstraction of real physical energy, and is indicative of the improbability or instability of a state. The energy of a given state is quantified by the alignment of the state **S** with the mean spins **h** and the couplings **J**:

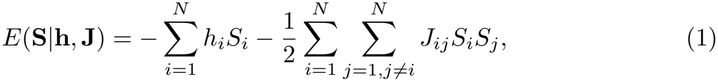

such that a high energy *E* indicates a high improbability of state **S**. To be converted into a true probability, we apply the exponential function [33] and divide by the sum of probabilities over all possible states. Applying this to the ensemble of all states, we get the Boltzmann distribution:

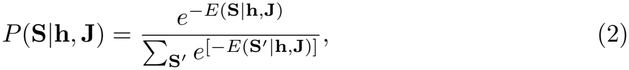

where 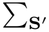 is the sum over all 2^*N*^ possible spin configurations and *E*(**S**|**h, J**) is given by Eq. 1. It so happens that this distribution is also the solution you would reach if you sought to find the most parsimonious model that accounts for means and correlations in a dataset. Such a model is one that incorporates all the structure of the data’s constraints (here, the means and correlations) and nothing more; this is the principle of maximum entropy [33]. Thus, the spin glass model is also called the pairwise maximum entropy distribution [32, 36].

## Model fitting by pseudo-likelihood maximization

From the parametrized spin-glass model, we may obtain the probability of any given state. Inversely, when the means and couplings are unknown, we may use the model to infer them from an empirical probability distribution obtained by spontaneous observation of the system.

The exact inference of the spin-glass model parameters from data (known as the inverse Ising problem) is computationally forbidding for large systems, but can be approximated using the pseudo-likelihood maximization (PLM). For time series data, PLM becomes exact as *t* → ∞. It involves the maximization of the likelihood of a single spin *S*_*i*_ given the parameters **h** and **J** and the rest of the spins fixed at **S**_*\***i**_, evaluated over all spins and at all time points, where the likelihood is given by [85, 87]:

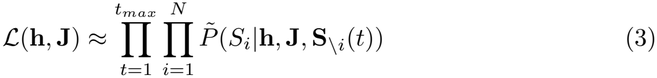

Maximization is achieved iteratively by gradient ascent over this likelihood, with the updating rule:

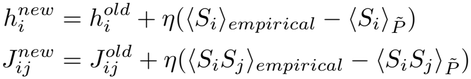

where *η* is the learning rate, and 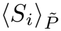 and 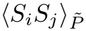 are the mean and correlation with respect to the distribution 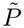, given by, respectively, [85]:

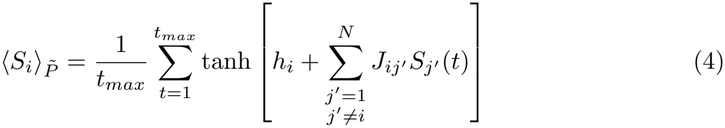

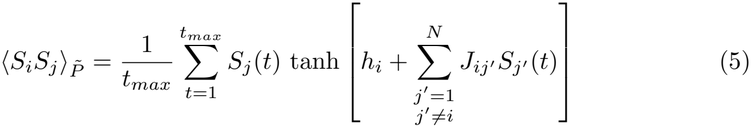

We used PLM to fit the spin-glass model parameters **h** and **J** separately for each recording (control and drug) of each participant. This is in contrast to previous studies in fMRI [44, 51], which fitted the model to the concatenated signal of several participants. This concatenation was necessary because PLM requires a large amount of data to perform accurately. Here, we capitalized on the high temporal resolution of MEG and EEG to obtain individualized spin-glass models (even with our coarse-graining to 100 Hz, we still obtain ∼ 100 times more time points than fMRI). In our fitting procedure, we used a learning rate of 0.05 and an error criterion of *ϵ* < 1 × 10^−8^.

### Estimating the steepness of the energy landscape

The energy of a given state of a spin-glass system is given by the Ising energy equation (Eq. 1). Having obtained the model parameters **ĥ** and **Ĵ**, we can now insert these parameters into Eq. 1 to calculate the energy *E*(**S**|**ĥ, Ĵ**) of a given spin state **S**. To estimate the variance of the energy landscape *σ*_*E*_ associated with a model {**ĥ, Ĵ**} (an index of the flatness or steepness of the landscape), we generated *N* = 10^6^ random spin vectors **S**, calculated their energies using Eq. 1, and took the standard deviation. To assess the reliability of these estimates, we repeated the calculation of *σ*_*E*_ with *N* ∈ {10, 10^2^, 10^3^, 10^4^, 10^5^, 10^6^, 10^7^}, for three random participants from the LSD study (see Supplementary Fig. 1).

### Energy landscape construction

The full energy landscape is much too large to compute, and even samplings of it are difficult to display due to the landscape’s high dimensionality. Instead of spanning two dimensions with a third dimension representing the energy, as described in Main, the spin-glass state space actually spans *N* dimensions, where *N* is the number of spins. Furthermore, these dimensions are not continuous-valued like the dimensions of space, but are binary, with domain {−1, +1}. The spin-glass state space is thus an *N*-dimensional hypercube, where every corner of the cube is a different spin configuration (see [88] for a visual depiction).

In order to produce intuitive visualizations of these landscapes (Fig. 1b), we generated semi-arbitrary two-dimensional slices through the landscape. First, we selected a random initial spin configuration **S**_**init**_ of length *N*. Then, for the *x*-axis, we iteratively flipped a random spin, without replacement, until half the spins were flipped. For the *y*-axis, we started from the same initial configuration **S**_**init**_ and flipped one of the remaining spins not flipped in axis *x*, randomly without replacement, until the remaining half of the spins were all flipped. We thus obtained two random spin-flip dimensions of length 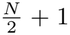 that each represent a semi-arbitrary foray through the full energy landscape (“semi” because we flip without replacement). Each point in the area spanned by these dimensions represents a spin configuration **S**(*x, y*) where the appropriate number of spins have been flipped in each dimension. By this scheme, 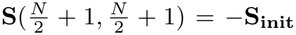. Finally, for the *z*-axis (the elevation), we computed the energy of the corresponding spin given **ĥ** and **Ĵ**, i.e. *z* = *E*(**S**(*x, y*)|**ĥ, Ĵ**), where *E*(.) is calculated using Eq. 1. We used the same series of spin flips (i.e., the same random seed) for all energy landscapes shown.

### Estimation of *G*_*ht*_ and *µ*_*bulk*_

To estimate *G*_*ht*_ and *µ*_*bulk*_, we had to first delineate the bulk and tail of the distribution. To do so, we adopted a semi-automated approach. First, we formed a probability density function (pdf) over weights for each participant by combining the weight distributions for their control and drug recordings. These pdfs assumed the same heavy-tail form as the weight distributions of the individual recordings. Then, modelling the bulk as roughly Gaussian and therefore symmetric about its peak, we reasoned that we could disentangle the bulk from the tail by subtracting the reversed left-hand side of the bulk from its right-hand side. In most cases, this created a clear gap between the bulk and the tail. The bulk-tail cutoff was then taken as the weight value corresponding to the first positive density value encountered after the peak. In cases where the subtraction produced all positive values, then the bulk-tail cutoff was manually selected as weight value corresponding to the deepest local minimum of the density between the bulk’s maximum density and the tail’s maximum density. Having obtained the bulk-tail cutoff value for each participant, we turned to each participant’s *J*_*ctrl*_-by-*J*_*drug*_ scatterplot to estimate *G*_*ht*_ and *µ*_*bulk*_, where *J*_*ctrl*_ and *J*_*drug*_ are the flattened weight matrices for the control and drug conditions, respectively. We designated the tail as all points that were situated above the cutoff on both axes of the scatterplot, and the bulk as all points below this cutoff on both axes. We then took the mean of the bulk weights as *µ*_*bulk*_. For *G*_*ht*_, we fit a linear regression-through-the-origin (RTO) to the tail weights, and took the slope. One participant from the perampanel dataset was excluded from this and further analyses due to missing data that precluded a proper alignment of *J*_*ctrl*_ and *J*_*drug*_.

### Phase diagram construction

Phase diagrams were constructed by first creating a range of incremental values of *µ*_*bulk*_ and *G*_*ht*_. The limits of the ranges were *µ*_*bulk*_ ∈ [−0.0075, 0.005] with a step of 0.0001 and *G*_*ht*_ ∈ [0.01, 2.0] with a step of 0.01 for MEG datasets; and *µ*_*bulk*_ ∈ [−0.12, 0.05] with a step of 0.001 and *G*_*ht*_ ∈ [0.01, 3.0] with a step of 0.1 for EEG datasets. The larger ranges needed in EEG to capture the full phase diagram were due to the smaller number of spins (i.e., channels in EEG and sensors in MEG), which incurred subsampling scaling effects (see Subsampling scaling correction). Next, for each coordinate pair (*µ*_*bulk*_, *G*_*ht*_), we linearly transformed the empirical **J** to obtain a series of surrogates weight matrices 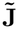 where *µ*_*bulk*_ and *G*_*ht*_ were modified, using:

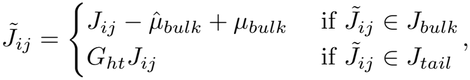

where 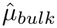 is the mean of the bulk weights of **J**, and *J*_*bulk*_ and *J*_*tail*_ are the bulk weights and tail weights, respectively. Meanwhile, **h** was fixed.

For each of these surrogate weight matrices, we generated simulated data using the Metropolis-Hastings algorithm [89] to sample from the Boltzmann distribution, following [44]. Starting with an initial spin configuration **S**, at each time step, a random spin *S*_*i*_ was selected and was flipped with probability min(*e*^−Δ*E*^, 1) where Δ*E* = *E*(**S**_**flipped**_) − *E*(**S**), **S**_**flipped**_ is the spin configuration with *S*_*i*_ flipped and **S** is the current spin configuration. This process was iterated *N* × 2 × 10^4^ times, and the current **S** was recorded every *N* time steps. The initial spin configuration was set uniformly randomly. This sampling process was repeated 10 times using different random seeds. The same 10 seeds were used for each phase diagram, such that the initial configurations, the random spin selections and the random probability thresholds were identical across diagrams.

For each run of simulated data, we discarded the first half of the samples as transient. From the latter half, we calculated the following observables: the absolute magnetization |*m*|, the Edwards-Anderson parameter *q*, the uniform susceptibility *χ*_*U*_, the spin-glass susceptibility *χ*_*SG*_ and the specific heat *C*, given by [26, 44, 90]:

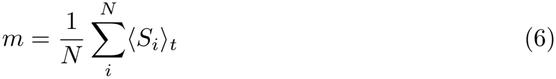

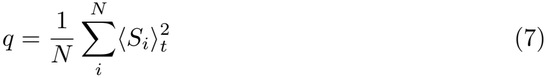

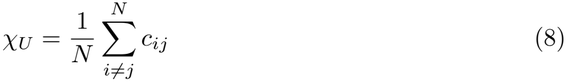

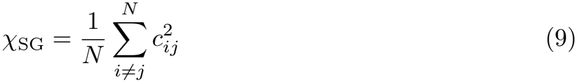

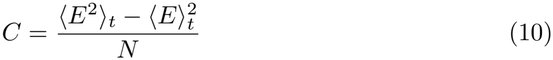

where ⟨.⟩_*t*_ is the average over time steps and *c*_*ij*_ is the covariance *c*_*ij*_ = ⟨*S*_*i*_*S*_*j*_⟩ − ⟨*S*_*i*_⟩⟨*S*_*j*_⟩, and *E* is obtained from Eq. 1. Taken together, these observables indicate the location of the phases and phase transitions of the spin glass model. The magnetization *m* is the order parameter of the prototypical F/P critical transition of the Ising and spin glass models. Its absolute value |*m*| is 1 when all spins are aligned (all +1 or all −1), and near 0 if they are randomly oriented. When |*m*| = 1, the system is in the F phase (Fig. 3a, top left). The Edwards-Anderson parameter *q* measures frozen disorder. It is near 1 when individual spins persist over time, whether or not they are aligned with other spins. The F and SG phases both maximize *q* (Fig. 3a, bottom left). In the P (disordered) phase, *m* = 0 and *q* = 0. Thus, *m* and *q* together are sufficient to delineate the F, P and SG phases. These three phases were present in our data-guided phase diagrams, in a similar but slightly different arrangement from the analytic SK diagram [44, 45]. The F/P and SG/F transitions formed a continuous line through the diagram, and were considered together as the F transition. The susceptibilities *χ*_*U*_ and *χ*_*SG*_ are measures of the sensitivity of the system to input, and are maximal at criticality around the F/P and SG/P transitions, respectively. Peaks of these susceptibilities at their respective transitions confirmed that the transitions in our data-guided phase diagrams were critical phase transitions (see Figs. 3a, top right and bottom right). The specific heat *C* is also a quantity that is maximized at criticality, although it is weaker and offset towards a higher temperature at the SG/P transition [43]. After calculating these observables for each of the 10 random-seed iterations at each coordinate (*µ*_*bulk*_, *G*_*ht*_), we averaged the observables over the iterations, yielding one phase diagram per observable (Figs. 3a and 5a). We produced phase diagrams for the control session only (placebo or rest) of each participant.

### Distances to criticality

The control parameters of the data-guided phase diagrams were chosen to follow the movement of the data; all psychedelics showed a change in the gain of the heavy tail, as well as a shift of the bulk’s mean. Thus, the phase diagrams constructed by sweeping through a broader range of these movements tell us what kinds of dynamics are being approached or receded from. When these phase diagrams happen to contain critical phase transitions, then they show us how these movements impacted the distance to the different types of criticality. Lastly, the positioning of the dynamical operating point within the phase diagram also provides information about global changes to the energy landscape.

To measure the distance to F and SG criticality for each recording, we first placed the operating points for the control and drug conditions within the control phase diagram. The control operating point was placed at 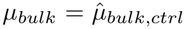 and *G*_*ht*_ = 1.0, and the drug-condition operating point was placed at 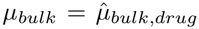 and *G*_*ht*_ = *Ĝ*_*ht*_, where 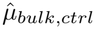 and 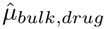 are the empirical means of the *J*_*bulk*_ for the control and drug conditions, respectively, and *Ĝ*_*ht*_ is the slope of the tail calculated from the participant’s *J*_*ctrl*_ to *J*_*drug*_ scatterplot.

Next, we marked the F and SG transitions in the phase diagrams. To obtain precise locations, we used *χ*_*U*_ and *χ*_*SG*_, which are expected to peak at the F and SG transitions, respectively. Because *χ*_*SG*_ was noisy, we first smoothed it along the *G*_*ht*_ direction using a 3rd-order Savitzky-Golay filter (window length = 25). The distances 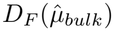 and *D*_*SG*_(*Ĝ*_*ht*_) between working point 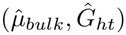 and the F and SG transitions, respectively, were given by

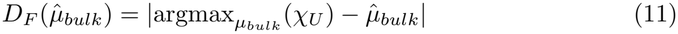

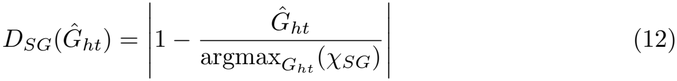

where 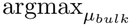 is taken along the row of *χ*_*U*_ at index *Ĝ*_*ht*_, and 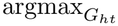 is taken along the column of *χ*_*SG*_ at index 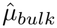.

The precise location of the phase transitions differed between the phase diagrams of different participants. In order to be able to plot several participants within a same phase diagram for visualization purposes as in Figs. 4 and 5a, we chose a representative phase diagram (from a participant in the LSD study), marked its F and SG transitions, and plotted the points and arrowheads such that they were at a distance 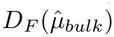 from the F/P transition and *D*_*SG*_(*Ĝ*_*ht*_) from the SG transition. For the EEG datasets, which had fewer spins (channels) than the MEG datasets, we applied subsampling scaling correction to bring all distances to the same scale (see next section).

### Subsampling scaling correction

The observed distance to criticality of a system is strongly biased by the number of recording sites, i.e. the degree of subsampling. The magnitude of this effect is often observed to occur as a power law of the subsampling size [91, 92]. To estimate this effect, we undertook a subsampling scaling analysis, using the ketamine dataset.

For each recording of the ketamine dataset, starting from the full complement of sensors (*N* = 272), we spatially coarse-grained the data by averaging spatially proximal clusters of sensors into *N* = 128, *N* = 64 or *N* = 32 virtual sensors. The clustering was achieved by hierarchical agglomerative clustering using the average linkage method and a Euclidean distance metric. Then, for the subsampled recordings, we reproduced the main analysis so as to obtain F and SG distances. Plotting the resulting distances by subsampling size in double logarithmic scale, we saw clear power law trends (Supplementary Fig. 3), indicating a subsampling scaling effect with exponents *α*_*F*_ = −2.2 and *α*_*SG*_ = −0.67.

To standardize distances from the EEG datasets for plotting and comparison with those of MEG datasets, we corrected the EEG-derived distances *D*_*F*_ and *D*_*SG*_ accordingly:

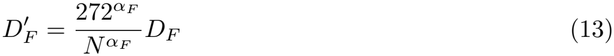

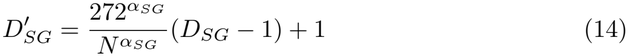

where *N* is the number of channels in the respective EEG dataset (i.e., *N* = 32 for the DMT dataset and *N* = 64 for the 5-MeO-DMT dataset).

### Surrogate tests of directionality

For participant samples that, under the effect of the drug, showed significant shifts of the dynamical operating points away from a critical transition in absolute terms, but not in relative terms, we sought to infer whether these shifts were specifically anti-critical or simply explainable by random effects. To do so, we simulated 1000 sets of random shifts with similar statistics to the empirical shifts. Specifically, each set of surrogate shifts was sampled from a Gaussian distribution with zero mean and the same standard deviation as the set of empirical shifts. The surrogate shifts were then applied to the empirical baseline operating points, and the resulting absolute distances to criticality were measured. The full distribution of surrogate absolute distances was then compared to the empirical absolute distances with an independent-samples *t*-test, with the null hypothesis that both distributions share the same mean. If the null hypothesis was supported, we inferred that the empirical shifts were random, and that the observed movement away from criticality was due to chance.

### Specific heat and susceptibility

Using the Ising energy equation (Eq. 1), we may calculate the energies of the actual spin vectors **S**_**data**_ taken directly from the binarized data. These are the states that were actually visited by the brain during the electrophysiological recording. The variance of the state energies visited by the system, divided by the number of spins, constitutes an estimate of the empirical specific heat *C* of the system (see Eq. 10). Meanwhile, the spin-glass susceptibility *χ*_*SG*_ was calculated directly from the covariance matrix of the binarized data, using Eq. 9.

### Statistics

Unless otherwise specified, *t*-tests were paired-samples, two-tailed *t*-tests, and *d* refers to the Cohen’s *d* effect size. RTO was performed using linear least squares regression with the intercept fixed to zero. For the weighted least squares model comparing *G*_*ht*_ values to 1.0, we used the `WLS` method from the `statsmodels` Python package, weighting each *G*_*ht*_ value by the inverse squared standard error of the corresponding RTO fit (weight = 1*/SE*^2^). We then obtained the weighted group mean *µ*_*w*_ and standard error *SE*_*w*_ by regressing against a vector of ones, and obtained a *t*-statistic by *t* = (*µ*_*w*_ − 1.0)*/SE*_*w*_.

## Data availability

Raw MEG data for LSD, ketamine, tiagabine and perampanel are freely available online [93]. Other data reported in this paper will be shared by the lead contact upon reasonable request.

## Code availability

Code is publicly available at https://github.com/jnobyrne/edgeofpy [94], including a Python library for fitting the spin-glass model to electrophysiological data.

## Supplementary information

The online version contains supplementary material.

## Acknowledgements

The authors wish to thank Hilbert Kappen and Eduardo Domínguez Vázquez for comments, and Hamza Abdelhedi for technical advice.

## Author information

### Contributions

J.O’B. conceptualized and designed the analysis, preprocessed the MEG data, performed the formal analyses, wrote the original draft of the manuscript and produced all figures. G.B., R.G.M., P.A.M.M. and J.I.S. conceptualized, designed and collected the data for the 5-MeO-DMT study and G.B. preprocessed the data. C.T. conceptualized, designed, and collected and preprocessed the data for the DMT study. R.L.C.-H. and S.D.M. conceptualized, designed, and collected the data for the LSD and psilocybin studies. S.D.M. conceptualized, designed, and collected the data for the ketamine, tiagabine and perampanel studies. K.J. supervised the conceptualization, design and performance of the formal analysis and the writing, and acquired funding. All authors contributed to interpretation of the results and commented on the manuscript draft.

## Supplementary Information

## The spin glass energy landscape as a Bayesian world model

A spin glass model [45] describes a system of *N* binary units **s** = (*s*_1_, …, *s*_*N*_) ∈ {−1, +1}^*N*^ whose pairwise interactions are captured by a coupling matrix *J*_*ij*_. The energy of a configuration is

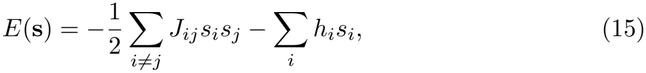

where ***h*** is a vector of local fields (biases). The probability of a given configuration **s** is given by the Boltzmann (Gibbs) distribution

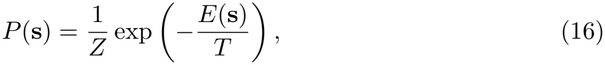

with partition function *Z* = ∑_**s**_ exp(−*E*(**s**)*/T*), where the sum runs over all 2^*N*^ configurations, and temperature *T*. Equations (15)–(16) therefore define a generative model over the full state space: the system implicitly assigns a probability to every possible configuration through the shape of its energy landscape.

In order for this generative model to reflect an outer sensory world, it requires (i) sensory inputs and (ii) learning based on these inputs. We may thus (i) partition the units into visible (sensory) variables **v** and hidden (latent) variables ***θ***, and (ii) implement a learning rule that adapts *J* such that the stationary distribution of the network matches the empirical data (e.g. contrastive Hebbian learning). This type of ‘learned spin glass’ is known as a Boltzmann machine [41]. In the brain, the visible units can be loosely taken as sensory neurons and the hidden units as interneurons and motor neurons.

The joint probability distribution over all visible and hidden units *P* (**v, *θ***) decomposes via the chain rule of probability into a prior *P* (***θ***) and a likelihood *P* (**v** | ***θ***):

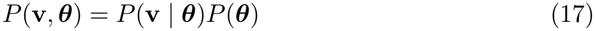

Clamping **v** to an observed stimulus and allowing ***θ*** to relax drives the network toward the posterior *P* (***θ*** | **v**) ∝ *P* (**v** | ***θ***), *P* (***θ***). The low-temperature limit (*T* → 0) corresponds to energy minimisation, steering the hidden units toward the posterior mode; at finite *T*, the stochastic dynamics instead draw approximate samples from the posterior. The interaction matrix *J* thus plays a dual role, simultaneously encoding the generative world model and specifying the inference procedure.

## Supplementary Note 2

### Steepness versus ruggedness in the energy landscape

In describing the effect of *G*_*ht*_ (the gain of the heavy-tail weight distribution in our inferred spin-glass model), it is critical to distinguish between the ruggedness and the steepness of the system’s landscape. Ruggedness characterizes the unevenness of the terrain and scales with the number of local minima. Steepness, conversely, describes the height of the energy barriers between these minima.

The bare energy of a configuration ***s*** (representing the instantaneous brain state) in a pairwise maximum entropy model is given by 15. In the following, it will be useful to refer to configurations ***s*** as microstates. When considering only this bare energy landscape, scaling the interaction weights *J*_*ij*_ (or, roughly equivalently, the heavy-tail weights) by any positive gain factor does not change the number of local minima. The spatial locations of the valleys remain invariant; what changes is strictly the depth of these valleys and the height of the barriers between them (i.e., the steepness).

To understand why ruggedness is often discussed in physics texts, one must consider the macroscopic behaviour of the system, which is governed by the free energy (*F*) landscape. Free energy balances the internal energy (*E*) and the system’s entropy (*S*), scaled by the temperature (*T*):

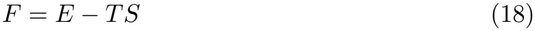

In this framework, temperature is akin to a rising water level that drowns and smooths out low-lying barriers and shallow valleys in the bare energy landscape. Meanwhile, entropy is a property of the landscape’s shape. Specifically, it is the logarithm of the number of microstates that make up a typical macroscopic valley. The temperature therefore dictates how much entropy matters; at high temperature, the scaling of microstates to macrostates that the entropy describes is simply drowned out, effectively smoothing the landscape. This “effective” landscape is the free energy landscape. Thus, increasing the gain (which is mathematically equivalent to lowering the temperature) does alter the ruggedness when considering the free energy landscape. As the system crosses into the spin-glass phase, the first peaks emerge from the high-temperature noise, shattering the landscape into a multitude of macroscopic minima.

In this paper, we have deliberately chosen to focus on the bare energy landscape rather than the free energy landscape. We hold the temperature constant, treating its effect simply as the intrinsic jitteriness of the state transitions (i.e., the jitteriness of the rolling ball). We do this for two reasons: first, to simplify the underlying physics; and second, because the erasure of valleys in the free energy landscape assumes a system at thermodynamic equilibrium. The brain, however, is a driven, non-equilibrium system. In its endless transient dynamics, the brain constantly “feels” the physical barriers of the energy landscape, making the steepness of the bare energy landscape a highly relevant and interpretable metric of brain dynamics, even outside of a purely spin-glass phase.

## Supplementary Results

### Drug-induced changes in non-tail weights

In the absence of a gain-like effect in the non-tail weights, which we termed the bulk, we probed for changes in the mean and standard deviation of these weights. The mean of the bulk weights *µ*_*bulk*_ was significantly increased for LSD (*t*_(18)_ = 5.85, *p* = 1.58×10^−5^, uncorrected, based on paired-samples t-tests, two-tailed, with Cohen’s *d* = 1.05) and psilocybin (*t*_(14)_ = 2.28, *p* = 0.039, *d* = 0.440), and decreased for DMT (*t*_(11)_ = −2.97, *p* = 0.013, *d* = −0.767), while no change was observed for 5-MeO-DMT or ketamine (*p >* 0.05). Meanwhile, among the antiepileptics, tiagabine showed a strong decrease (*t*_(14)_ = −6.13, *p* = 2.62 × 10^−5^, *d* = −1.98) while perampanel showed no change (*p >* 0.05). The standard deviation of the bulk *σ*_*bulk*_ showed significant, but less substantial and less consistent decreases under LSD (*t* = −3.01, *p* = 0.00754,, *d* = −0.347), DMT (*t*_(11)_ = −2.42, *p* = 0.034, *d* = −0.400) and ketamine (*t* = −2.84, *p* = 0.011, *d* = 0.450,), with psilocybin and 5-MeO-DMT showing no consistent change (*p >* 0.05).

## Supplementary Tables

**Supplementary Table 1:**
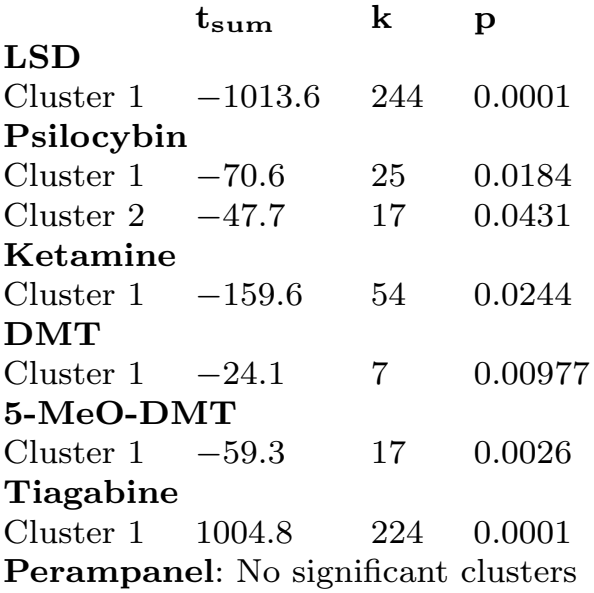
Results of cluster-based permutation tests on sensor-wise top-decile coupling weights contrasting control and drug conditions.

**Supplementary Table 2:**
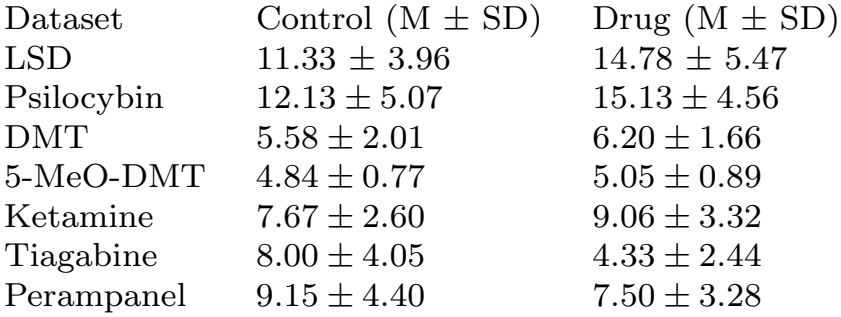
Summary of the number of ICA components excluded per recording in each dataset.

| Dataset | Control (M ± SD) | Drug (M ± SD) |
|---|---|---|
| LSD | 11.33 ± 3.96 | 14.78 ± 5.47 |
| Psilocybin | 12.13 ± 5.07 | 15.13 ± 4.56 |
| DMT | 5.58 ± 2.01 | 6.20 ± 1.66 |
| 5-MeO-DMT | 4.84 ± 0.77 | 5.05 ± 0.89 |
| Ketamine | 7.67 ± 2.60 | 9.06 ± 3.32 |
| Tiagabine | 8.00 ± 4.05 | 4.33 ± 2.44 |
| Perampanel | 9.15 ± 4.40 | 7.50 ± 3.28 |

**Supplementary Table 3:**
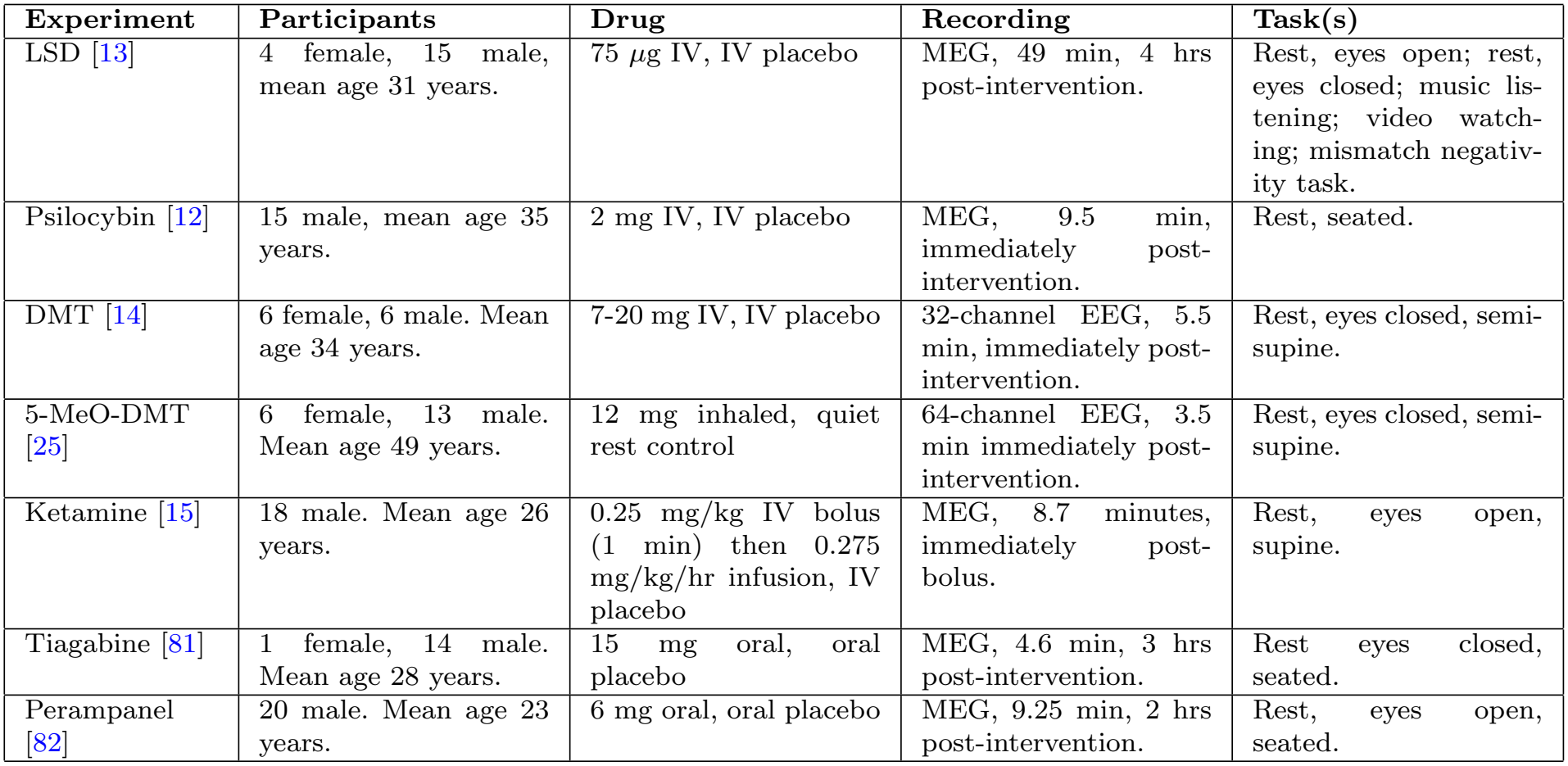
Summary of key information about the recording conditions of each dataset.

## Supplementary Figures

**Supplementary Fig. 1.**
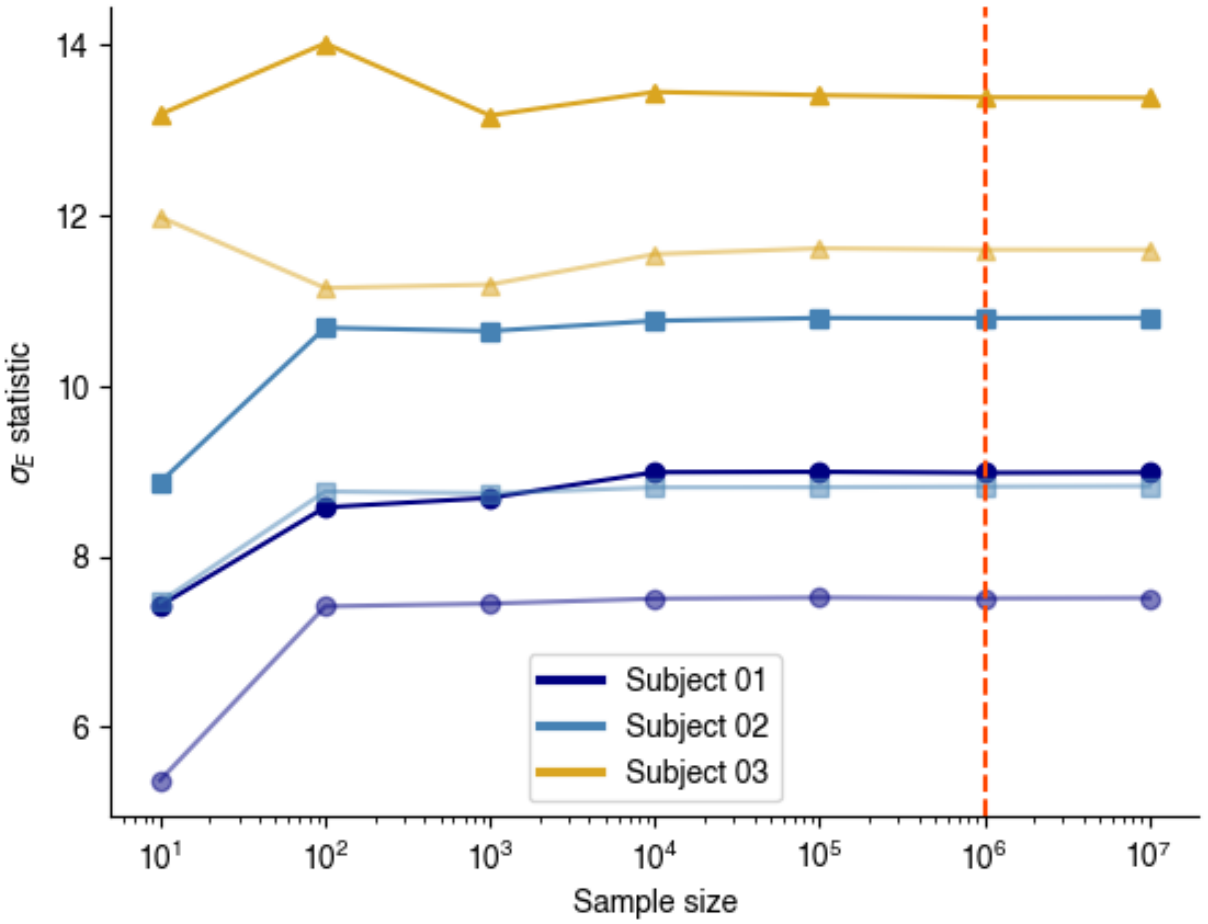
Stability analysis of the *σ*_*E*_ statistic. The standard deviation of the energy landscape *σ*_*E*_ was calculated for sample sizes ranging in orders of magnitude from 10 to 10 million, for three participants of the LSD dataset. The darker shade of each line color indicates the *σ*_*E*_ of the placebo recording, and the lighter shade indicates that of the LSD recording. Estimates appear to stabilize between 10^4^ and 10^5^ samples. The dashed red line indicates the sample size used in the main analysis.

**Supplementary Fig. 2.**
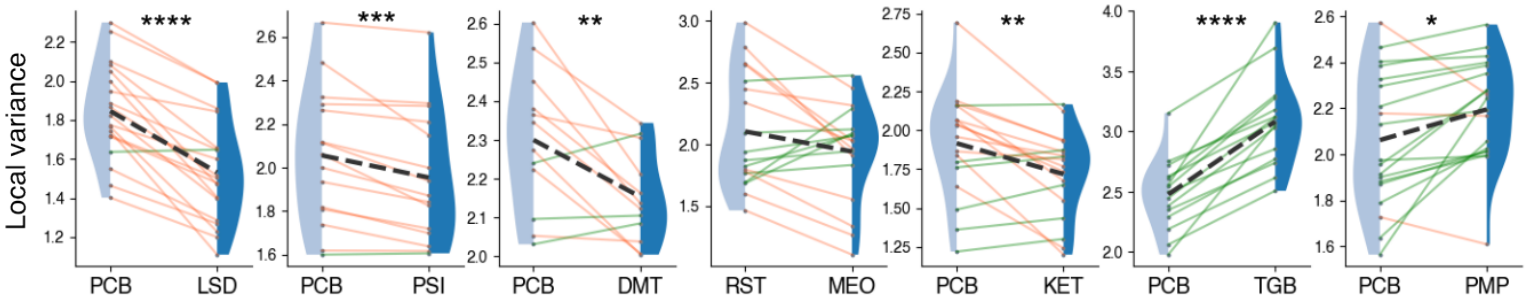
Local variance of the energy landscape. In order to measure the small-scale flatness or steepness of the energy landscape, we generated 100,000 random spin configurations and for each one, calculated their energy before and after randomly flipping one of its spins. The standard deviation of the change in energy is the local variance (*y*-axis). Local variance significantly decreased for LSD, psilocybin, DMT and ketamine, and significantly increased for tiagabine and perampanel, whereas there was no significant change for 5-MeO-DMT. As expected, local variance was highly correlated to the *σ*_*E*_ across all datasets (*p* < 0.0001, Pearson’s *r*).

**Supplementary Fig. 3.**
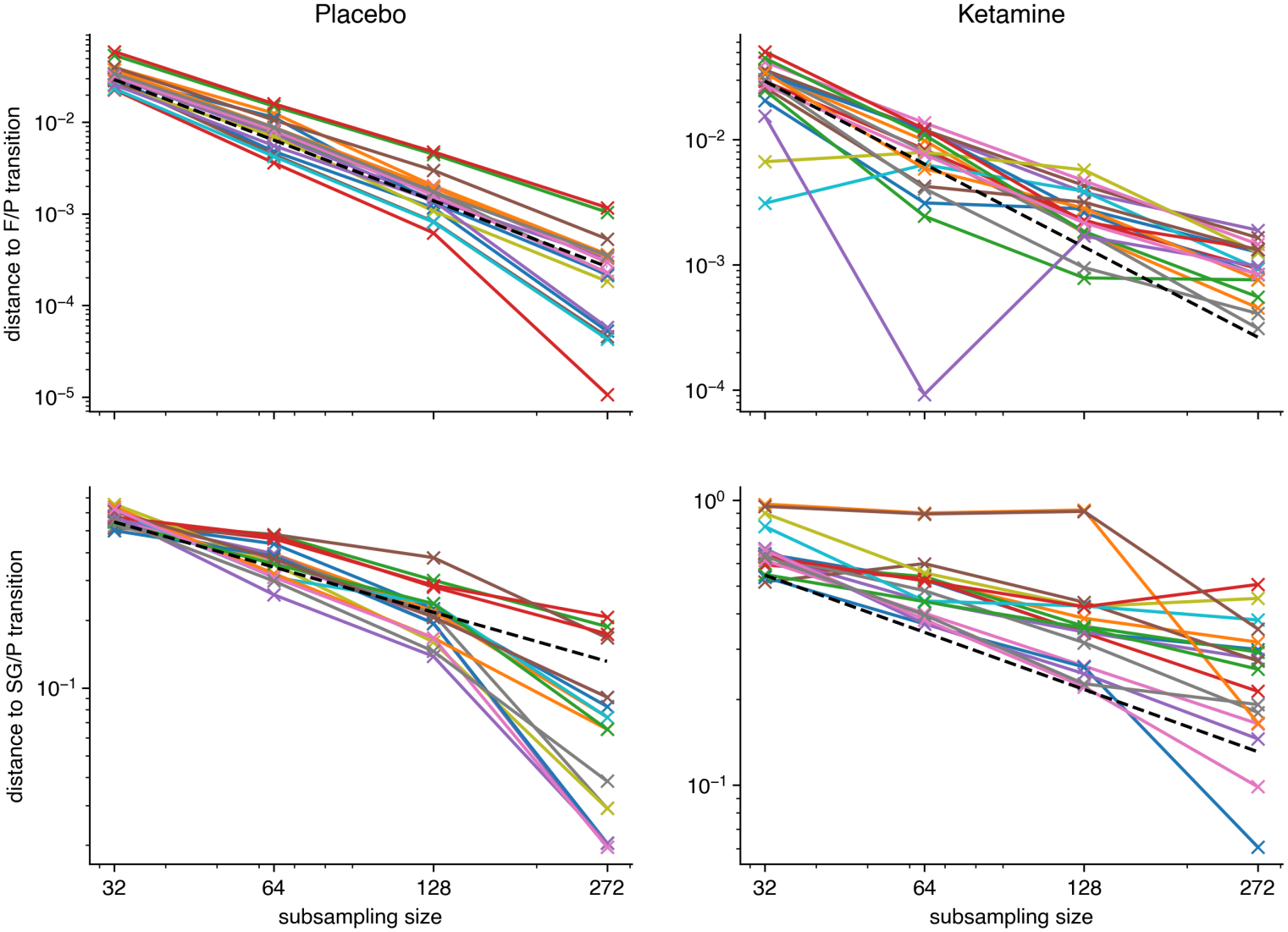
Apparent distance to criticality shrinks as a power law of the subsampling size. The left column shows the placebo recordings, and the right column the ketamine recordings. The black dotted lines indicate the estimated power law slopes.

**Supplementary Fig. 4.**
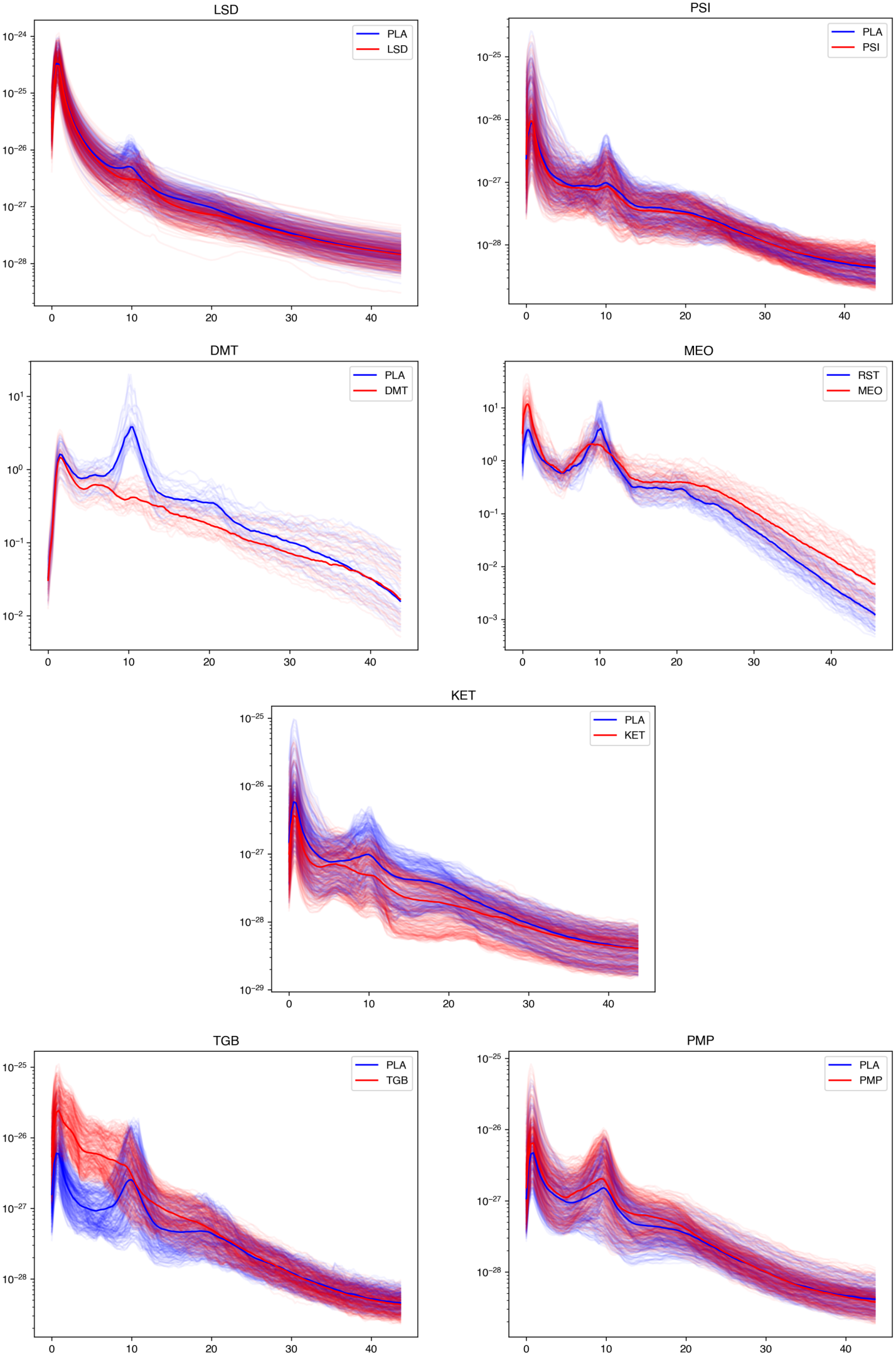
Power spectral density plots, averaged per condition. The *x*-axis is frequency (Hz), and the *y*-axis is spectral power. Pale lines are the channel-wise medians across subjects, and dark lines are the median across channels and subjects. We used Welch’s method with a 2 s Hamming window and linear detrending. DMT *N,N*-dimethyltryptamine, LSD lysergic acid diethylamide, KET ketamine, MEO 5-methoxy-*N,N*-dimethyltryptamine, PLA placebo, PMP perampanel, PSI psilocybin, TGB tiagabine.

**Supplementary Fig. 5.**
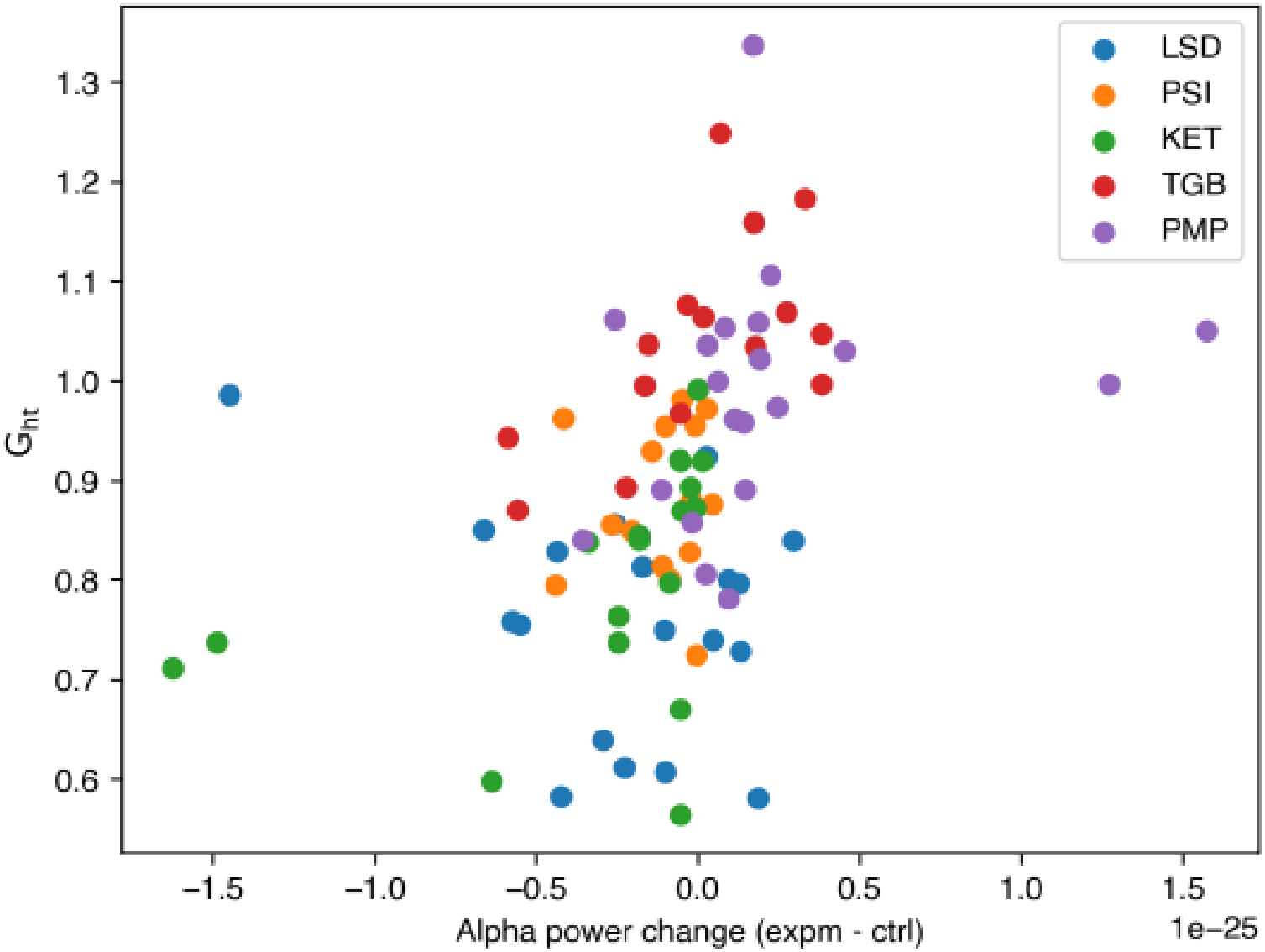
Correlation between alpha power change and attenuation of the heavy-tail coupling weights. Reductions of alpha-band (8-13 Hz) electrophysiological power are among the most reliable biomarkers of the psychedelic state [12–15, 25, 74]. We asked to what extent changes in alpha power were correlated with the main effect of psychedelics on the phase diagram, namely the change in the distance to the SG transition. To do so, we first produced power spectral density plots (PSD) for each recording (Supplementary Fig. 4). Alpha power was taken as the sum of power values between 8 Hz and 13 Hz, averaged across channels. Pooling all subject-wise alpha power values for the MEG datasets (LSD, psilocybin, ketamine, tiagabine and perampanel), we found no correlation between the alpha power and the SG signed distance 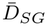 (Pearson’s *r* = 0.049, *p >* 0.05). But when correlating the change in alpha power with the change in 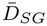 from control to drug recordings, we detected a moderate positive relationship (*r* = 0.38, *p* < 0.001). Note that by construction, 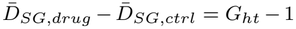. For simplicity, therefore, we show the correlation with *G*_*ht*_. This correlation implies that a greater reduction in alpha power from control to drug conditions was associated with an attenuation of the heavy tail weights, and a movement away from the SG transition, towards the P phase. This suggests a link between electrophysiological alpha power and the strength of the local, positive heavy tail connections observed in our models. This is expected, as low-frequency electrophysiological power largely arises from the locally correlated firing of pyramidal neurons.

**Supplementary Fig. 6.**
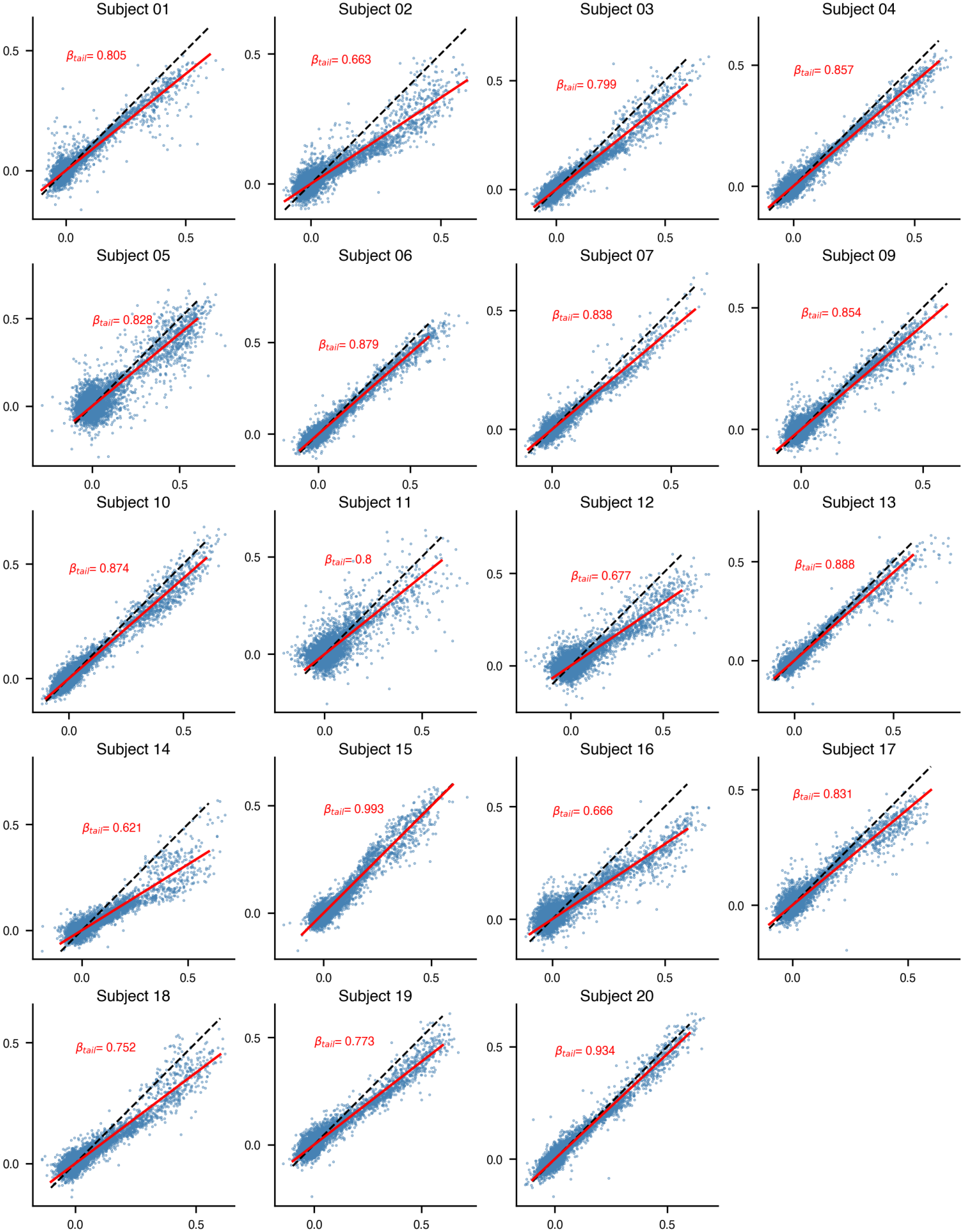
Within-subject comparison of coupling weights, LSD vs. placebo. The *x*-axis is the weight in the placebo condition and the *y*-axis is the weight in the LSD condition. The black dashed line indicates parity and the red line shows the RTO best fit, whose slope *G*_*ht*_ is indicated in red.

**Supplementary Fig. 7.**
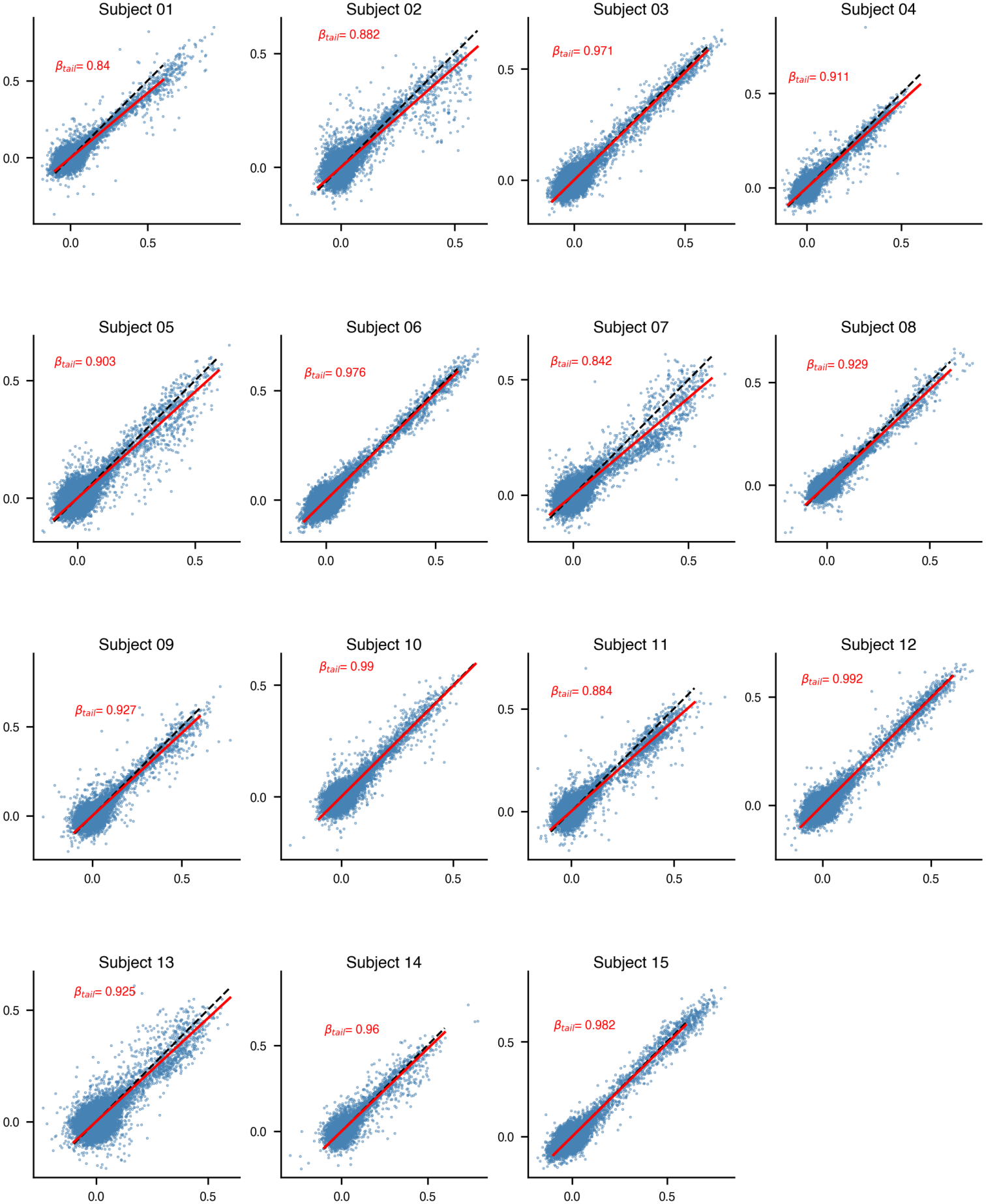
Within-subject comparison of coupling weights, psilocybin vs. placebo. The *x*-axis is the weight in the placebo condition and the *y*-axis is the weight in the psilocybin condition. The black dashed line indicates parity and the red line shows the RTO best fit, whose slope *G*_*ht*_ is indicated in red.

**Supplementary Fig. 8.**
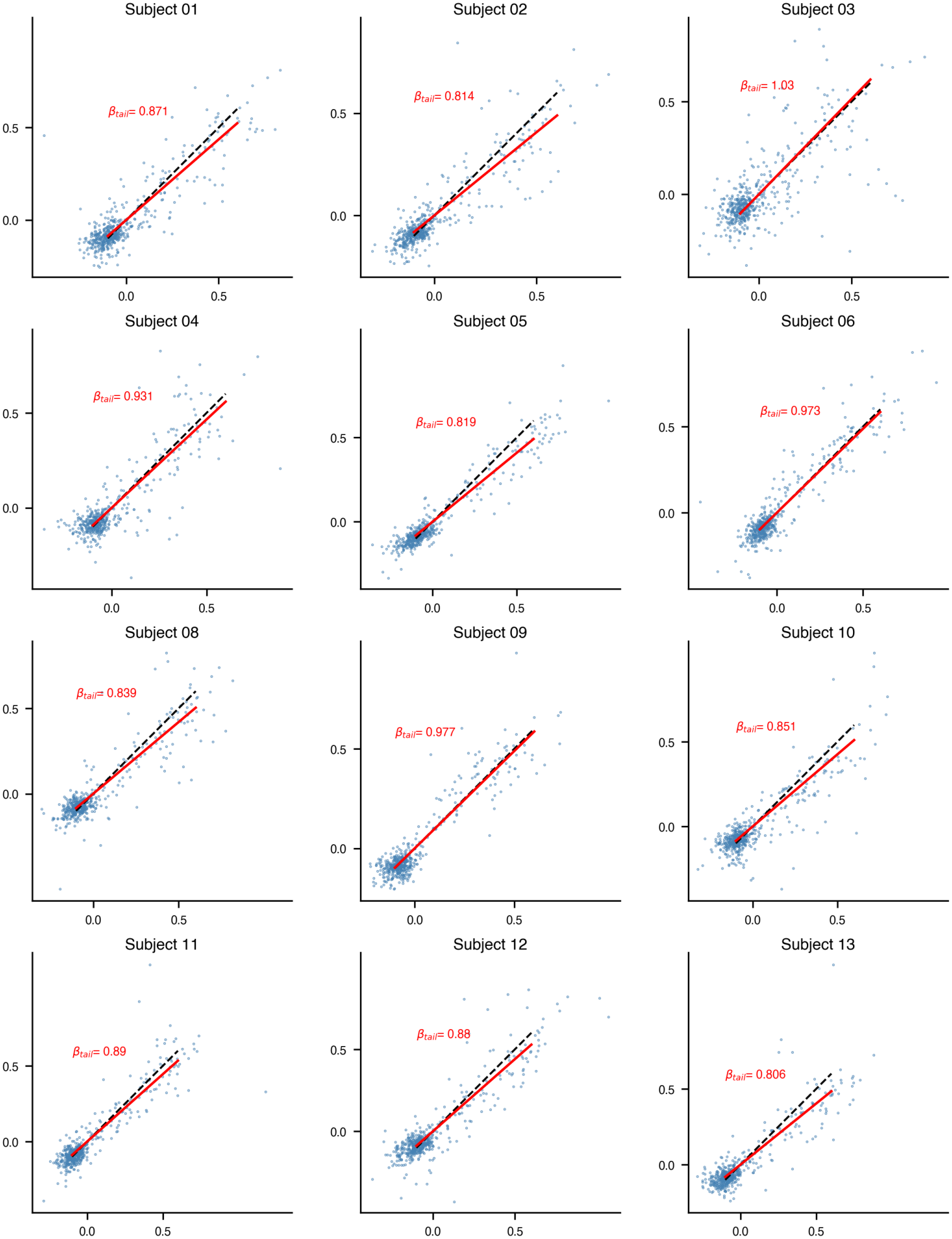
Within-subject comparison of coupling weights, DMT vs. placebo. The *x*-axis is the weight in the placebo condition and the *y*-axis is the weight in the DMT condition. The black dashed line indicates parity and the red line shows the RTO best fit, whose slope *G*_*ht*_ is indicated in red.

**Supplementary Fig. 9.**
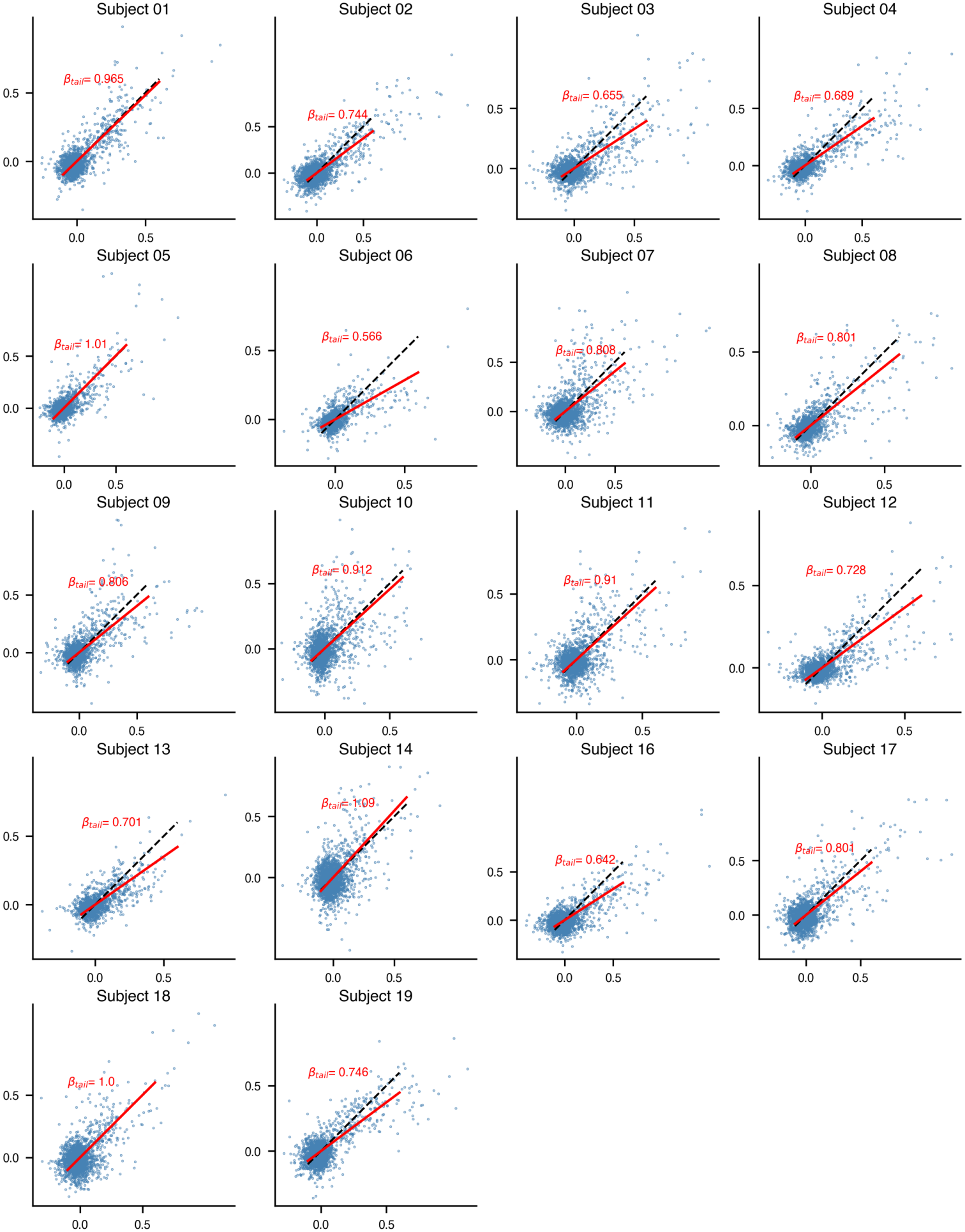
Within-subject comparison of coupling weights, 5-MeO-DMT vs. rest. The *x*-axis is the weight in the rest condition and the *y*-axis is the weight in the MEO condition. The black dashed line indicates parity and the red line shows the RTO best fit, whose slope *G*_*ht*_ is indicated in red.

**Supplementary Fig. 10.**
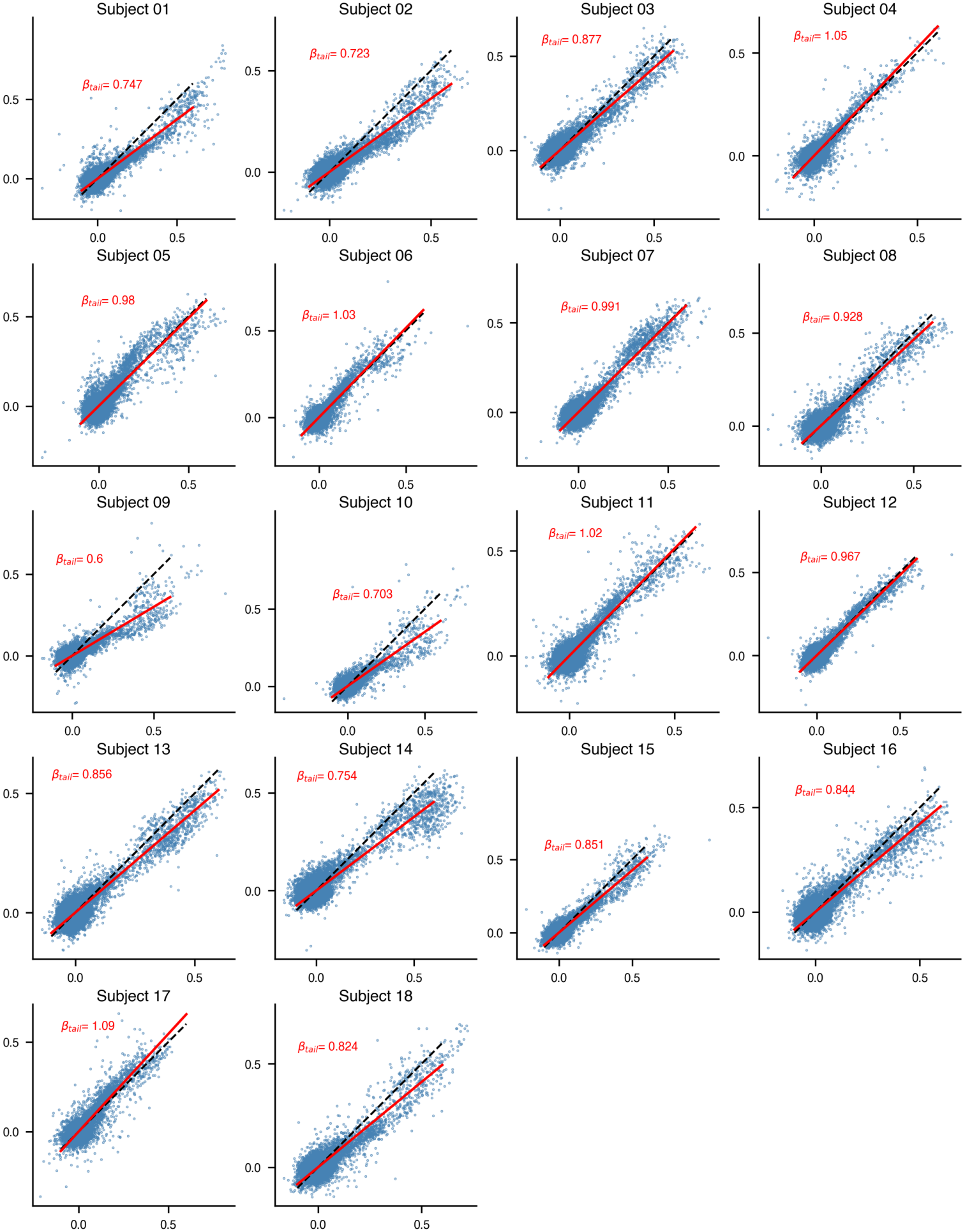
Within-subject comparison of coupling weights, ketamine vs. placebo. The *x*-axis is the weight in the placebo condition and the *y*-axis is the weight in the ketamine condition. The black dashed line indicates parity and the red line shows the RTO best fit, whose slope *G*_*ht*_ is indicated in red.

**Supplementary Fig. 11.**
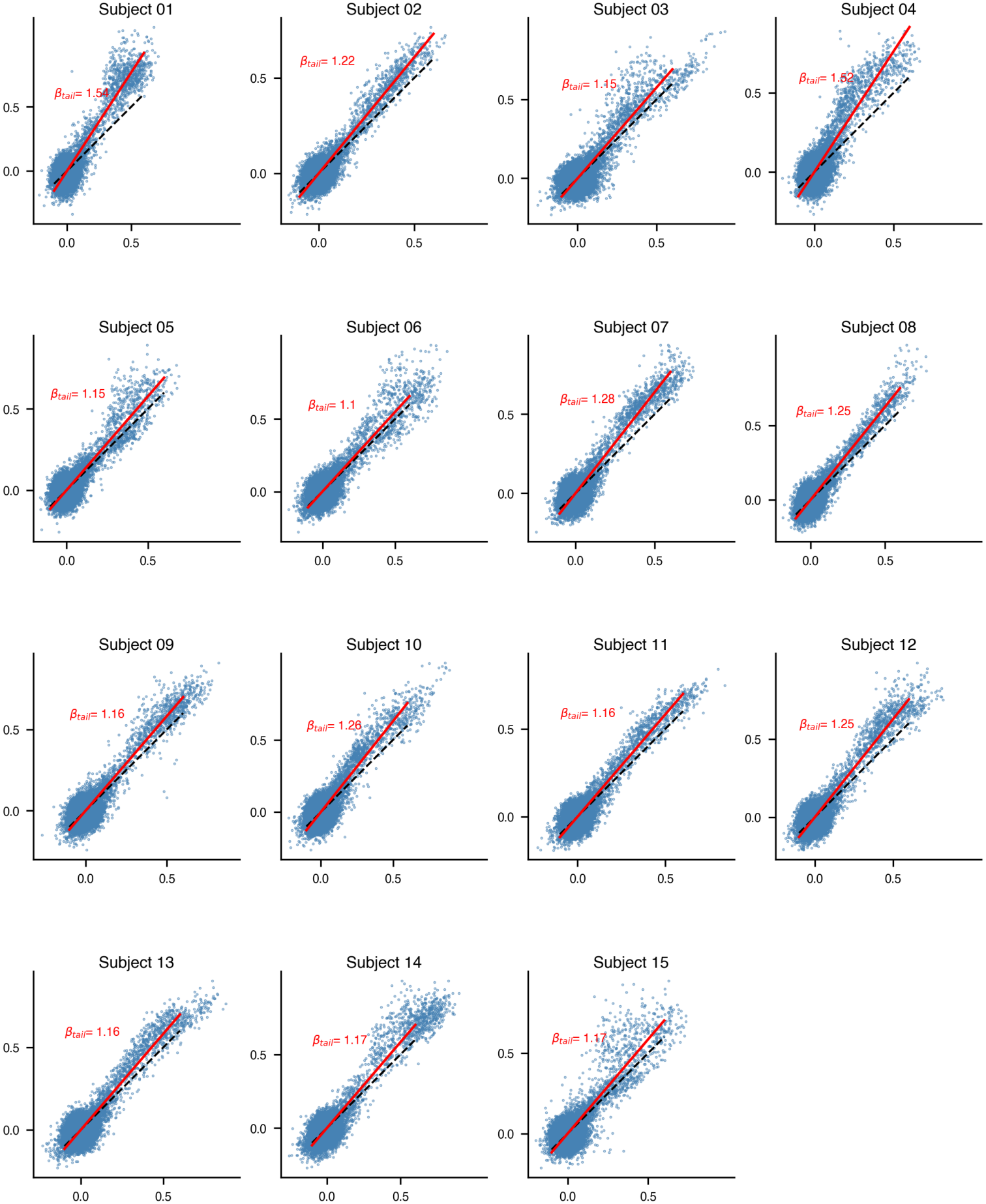
Within-subject comparison of coupling weights, tiagabine vs. placebo. The *x*-axis is the weight in the placebo condition and the *y*-axis is the weight in the tiagabine condition. The black dashed line indicates parity and the red line shows the RTO best fit, whose slope *G*_*ht*_ is indicated in red.

**Supplementary Fig. 12.**
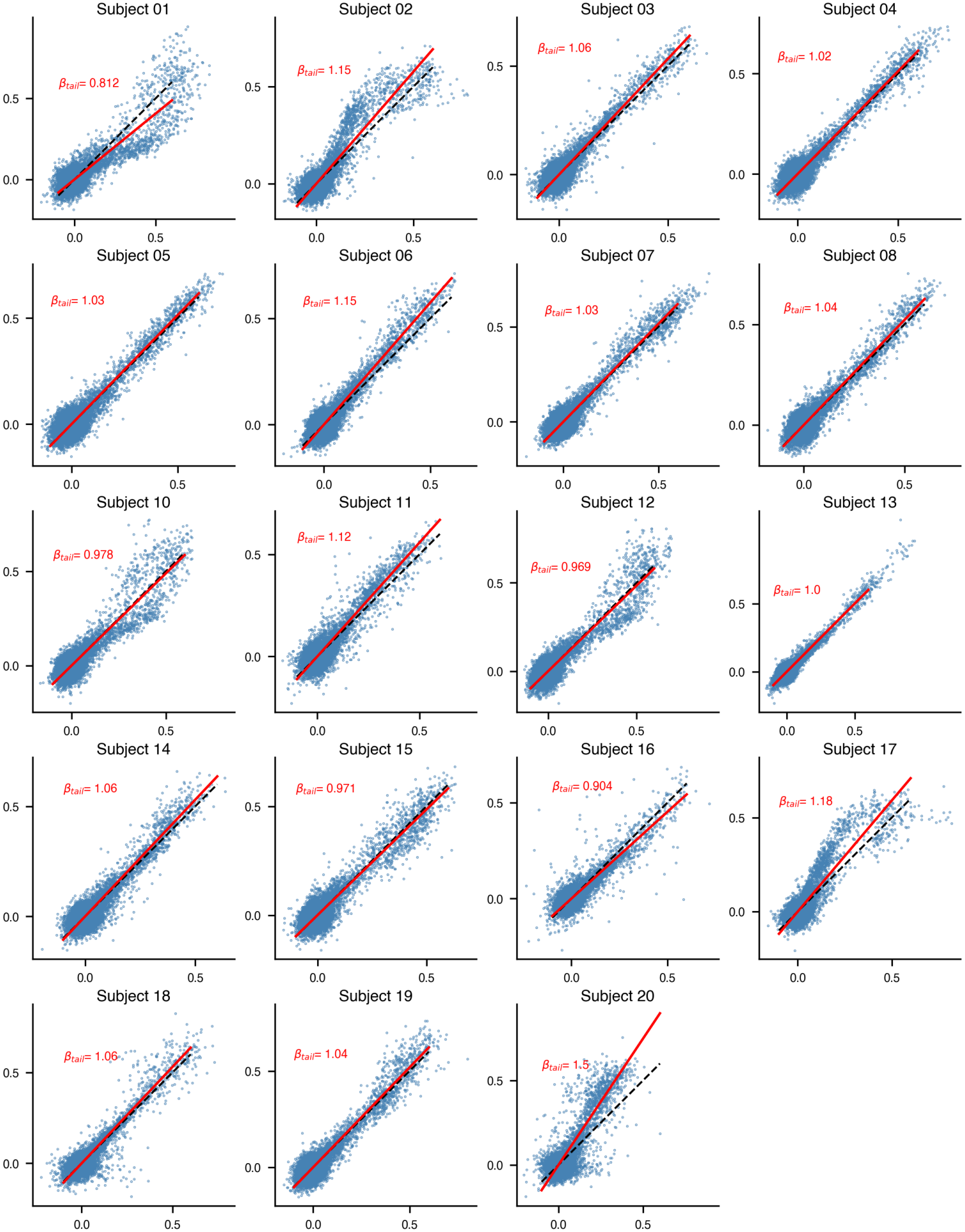
Within-subject comparison of coupling weights, perampanel vs. placebo. The *x*-axis is the weight in the placebo condition and the *y*-axis is the weight in the perampanel condition. The black dashed line indicates parity and the red line shows the RTO best fit, whose slope *G*_*ht*_ is indicated in red.

