## Supplementary Information for "Psychedelics flatten the brain’s energy landscape"

**This document contains:**
Supplementary Results
Supplementary Table 1
Supplementary Table 2
Supplementary Figure 1
Supplementary Figure 2
Supplementary Figure 3
Supplementary Figure 4
Supplementary Figure 5
Supplementary Figure 6
Supplementary Figure 7
Supplementary Figure 8
Supplementary Figure 9
Supplementary Figure 10
Supplementary Figure 11
Supplementary Figure 12

### Supplementary Note 1

#### The spin glass energy landscape as a Bayesian world model

A spin glass model [45] describes a system of $N$ binary units $\mathbf{s} = (s_1, \ldots, s_N) \in \{-1, +1\}^N$ whose pairwise interactions are captured by a coupling matrix $J_{ij}$. The energy of a configuration is

$$E(\mathbf{s}) = -\frac{1}{2} \sum_{i \neq j} J_{ij} s_i s_j - \sum_i h_i s_i, \tag{15}$$

where $\boldsymbol{h}$ is a vector of local fields (biases). The probability of a given configuration $\mathbf{s}$ is given by the Boltzmann (Gibbs) distribution

$$P(\mathbf{s}) = \frac{1}{Z} \exp\left(-\frac{E(\mathbf{s})}{T}\right), \tag{16}$$

with partition function $Z = \sum_{\mathbf{s}} \exp(-E(\mathbf{s})/T)$, where the sum runs over all $2^N$ configurations, and temperature $T$. Equations (15)–(16) therefore define a generative model over the full state space: the system implicitly assigns a probability to every possible configuration through the shape of its energy landscape.

In order for this generative model to reflect an outer sensory world, it requires (i) sensory inputs and (ii) learning based on these inputs. We may thus (i) partition the units into visible (sensory) variables $\mathbf{v}$ and hidden (latent) variables $\boldsymbol{\theta}$, and (ii) implement a learning rule that adapts $J$ such that the stationary distribution of the network matches the empirical data (e.g. contrastive Hebbian learning). This type of 'learned spin glass' is known as a Boltzmann machine [41]. In the brain, the visible units can be loosely taken as sensory neurons and the hidden units as interneurons and motor neurons.

The joint probability distribution over all visible and hidden units $P(\mathbf{v}, \boldsymbol{\theta})$ decomposes via the chain rule of probability into a prior $P(\boldsymbol{\theta})$ and a likelihood $P(\mathbf{v} \mid \boldsymbol{\theta})$:

$$P(\mathbf{v}, \boldsymbol{\theta}) = P(\mathbf{v} \mid \boldsymbol{\theta}) P(\boldsymbol{\theta}) \tag{17}$$

Clamping $\mathbf{v}$ to an observed stimulus and allowing $\boldsymbol{\theta}$ to relax drives the network toward the posterior $P(\boldsymbol{\theta} \mid \mathbf{v}) \propto P(\mathbf{v} \mid \boldsymbol{\theta}), P(\boldsymbol{\theta})$. The low-temperature limit ($T \to 0$) corresponds to energy minimisation, steering the hidden units toward the posterior mode; at finite $T$, the stochastic dynamics instead draw approximate samples from the posterior. The interaction matrix $J$ thus plays a dual role, simultaneously encoding the generative world model and specifying the inference procedure.

### Supplementary Tables

**Supplementary Table 1:** Results of cluster-based permutation tests on sensor-wise top-decile coupling weights contrasting control and drug conditions

| | $\mathbf{t_{sum}}$ | **k** | **p** |
| --- | --- | --- | --- |
| **LSD** | | | |
| Cluster 1 | −1013.6 | 244 | 0.0001 |
| **Psilocybin** | | | |
| Cluster 1 | −70.6 | 25 | 0.0184 |
| Cluster 2 | −47.7 | 17 | 0.0431 |
| **Ketamine** | | | |
| Cluster 1 | −159.6 | 54 | 0.0244 |
| **DMT** | | | |
| Cluster 1 | −24.1 | 7 | 0.00977 |
| **5-MeO-DMT** | | | |
| Cluster 1 | −59.3 | 17 | 0.0026 |
| **Tiagabine** | | | |
| Cluster 1 | 1004.8 | 224 | 0.0001 |
| **Perampanel**: No significant clusters | | | |

**Supplementary Table 2:** Summary of the number of ICA components excluded per recording in each dataset

| Dataset | Control (M ± SD) | Drug (M ± SD) |
| --- | --- | --- |
| LSD | 11.33 ± 3.96 | 14.78 ± 5.47 |
| Psilocybin | $12.13 \pm 5.07$ | $15.13 \pm 4.56$ |
| DMT | $5.58 \pm 2.01$ | $6.20 \pm 1.66$ |
| 5-MeO-DMT | $4.84 \pm 0.77$ | $5.05 \pm 0.89$ |
| Ketamine | $7.67 \pm 2.60$ | $9.06 \pm 3.32$ |
| Tiagabine | $8.00 \pm 4.05$ | $4.33 \pm 2.44$ |
| Perampanel | $9.15 \pm 4.40$ | $7.50 \pm 3.28$ |

**Supplementary Table 3:** Summary of key information about the recording conditions of each dataset.

| Experiment | Participants | Drug | Recording | Task(s) |
|---|---|---|---|---|
| LSD [13] | 4 female, 15 male, mean age 31 years. | 75 $\mu$g IV, IV placebo | MEG, 49 min, 4 hrs post-intervention. | Rest, eyes open; rest, eyes closed; music listening; video watching; mismatch negativity task. |
| Psilocybin [12] | 15 male, mean age 35 years. | 2 mg IV, IV placebo | MEG, 9.5 min, immediately post-intervention. | Rest, seated. |
| DMT [14] | 6 female, 6 male. Mean age 34 years. | 7-20 mg IV, IV placebo | 32-channel EEG, 5.5 min, immediately post-intervention. | Rest, eyes closed, semi-supine. |
| 5-MeO-DMT [25] | 6 female, 13 male. Mean age 49 years. | 12 mg inhaled, quiet rest control | 64-channel EEG, 3.5 min immediately post-intervention. | Rest, eyes closed, semi-supine. |
| Ketamine [15] | 18 male. Mean age 26 years. | 0.25 mg/kg IV bolus (1 min) then 0.275 mg/kg/hr infusion, IV placebo | MEG, 8.7 minutes, immediately post-bolus. | Rest, eyes open, supine. |
| Tiagabine [81] | 1 female, 14 male. Mean age 28 years. | 15 mg oral, oral placebo | MEG, 4.6 min, 3 hrs post-intervention. | Rest eyes closed, seated. |
| Perampanel [82] | 20 male. Mean age 23 years. | 6 mg oral, oral placebo | MEG, 9.25 min, 2 hrs post-intervention. | Rest, eyes open, seated. |

### Supplementary Figures

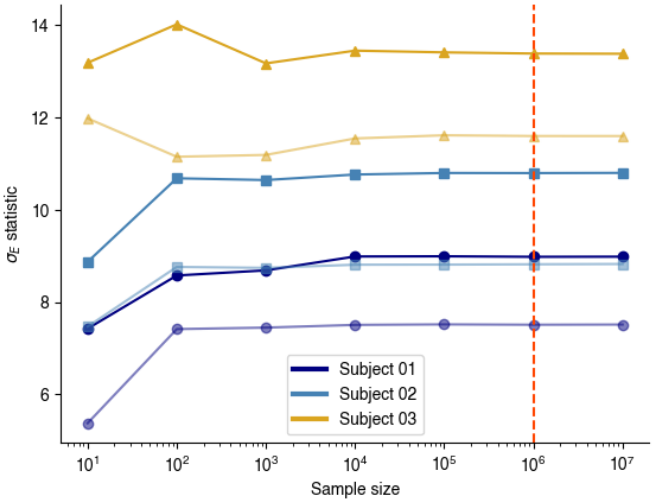


**Supplementary Fig. 1. Stability analysis of the $\sigma_E$ statistic** The standard deviation of the energy landscape $\sigma_E$ was calculated for sample sizes ranging in orders of magnitude from 10 to 10 million, for three participants of the LSD dataset. The darker shade of each line color indicates the $\sigma_E$ of the placebo recording, and the lighter shade indicates that of the LSD recording. Estimates appear to stabilize between $10^4$ and $10^5$ samples. The dashed red line indicates the sample size used in the main analysis.

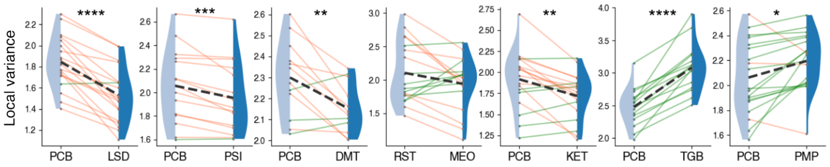


**Supplementary Fig. 2. Local variance of the energy landscape** In order to measure the small-scale flatness or steepness of the energy landscape, we generated 100,000 random spin configurations and for each one, calculated their energy before and after randomly flipping one of its spins. The standard deviation of the change in energy is the local variance ($y$-axis). Local variance significantly decreased for LSD, psilocybin, DMT and ketamine, and significantly increased for tiagabine and perampanel, whereas there was no significant change for 5-MeO-DMT. As expected, local variance was highly correlated to the $\sigma_E$ across all datasets ($p < 0.0001$, Pearson's $r$).

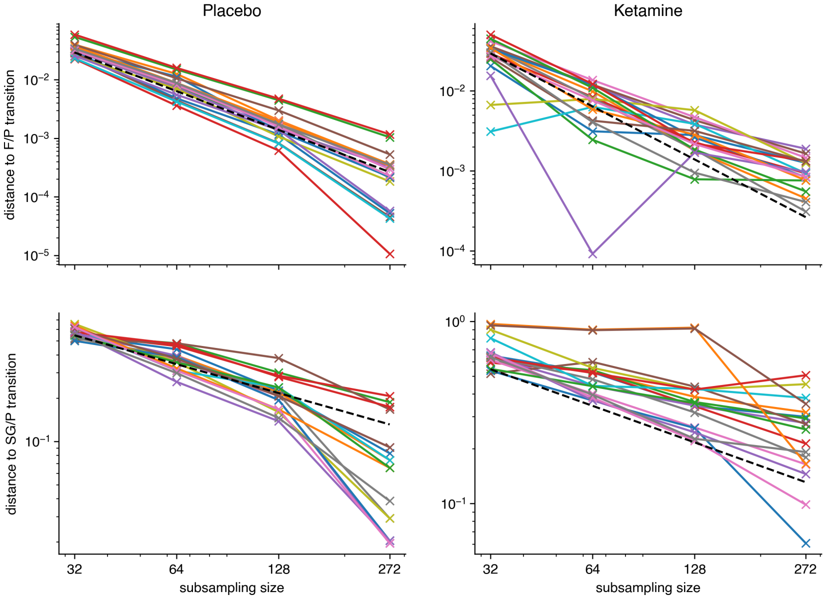



**Supplementary Fig. 3. Apparent distance to criticality shrinks as a power law of the subsampling size.** The left column shows the placebo recordings, and the right column the ketamine recordings. The black dotted lines indicate the estimated power law slopes.

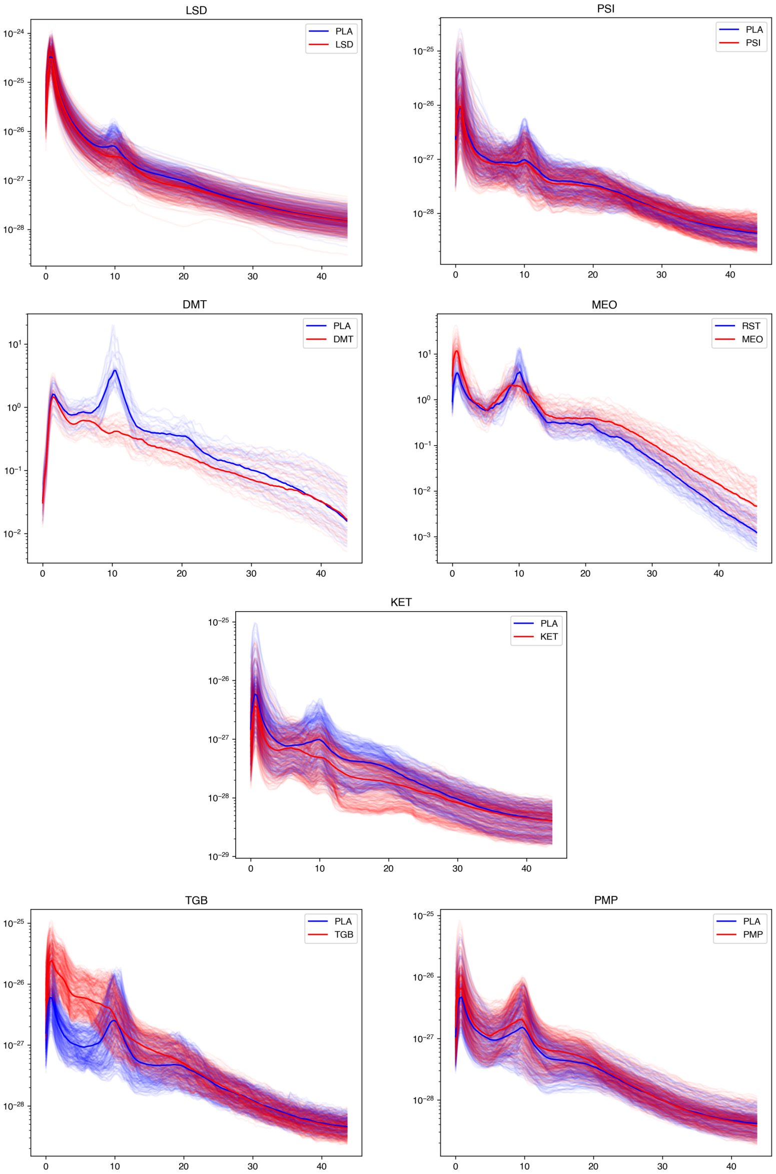


**Supplementary Fig. 4. Power spectral density plots, averaged per condition.** The $x$-axis is frequency (Hz), and the $y$-axis is spectral power. Pale lines are the channel-wise medians across subjects, and dark lines are the median across channels and subjects. We used Welch's method with a 2 s Hamming window and linear detrending. DMT *N,N*-dimethyltryptamine, LSD lysergic acid diethylamide, KET ketamine, MEO 5-methoxy-*N,N*-dimethyltryptamine, PLA placebo, PMP perampanel, PSI psilocybin, TGB tiagabine.

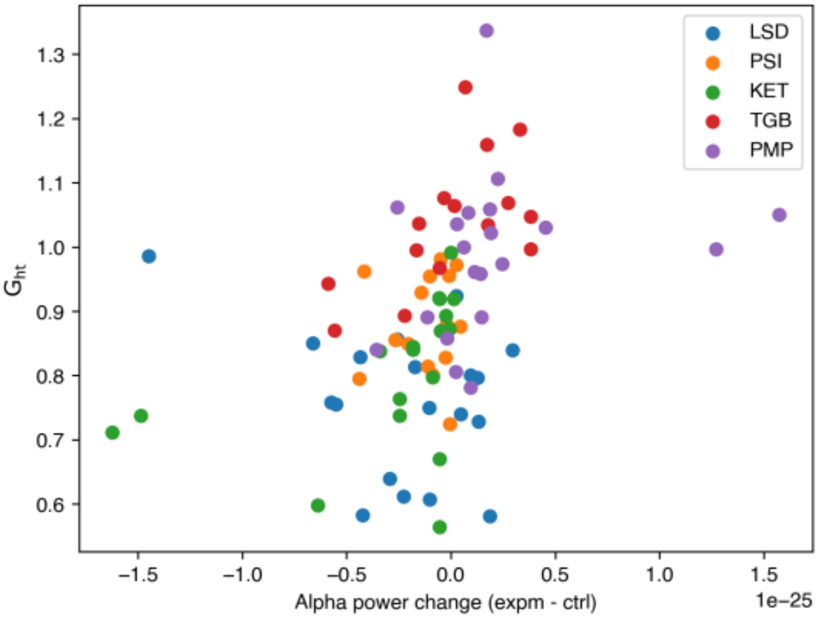


**Supplementary Fig. 5. Correlation between alpha power change and attenuation of the heavy-tail coupling weights** Reductions of alpha-band (8-13 Hz) electrophysiological power are among the most reliable biomarkers of the psychedelic state [12–15, 25, 74]. We asked to what extent changes in alpha power were correlated with the main effect of psychedelics on the phase diagram, namely the change in the distance to the SG transition. To do so, we first produced power spectral density plots (PSD) for each recording (Supplementary Fig. 4). Alpha power was taken as the sum of power values between 8 Hz and 13 Hz, averaged across channels. Pooling all subject-wise alpha power values for the MEG datasets (LSD, psilocybin, ketamine, tiagabine and perampanel), we found no correlation between the alpha power and the SG signed distance $\bar{D}_{SG}$ (Pearson's $r = 0.049$, $p > 0.05$). But when correlating the change in alpha power with the change in $\bar{D}_{SG}$ from control to drug recordings, we detected a moderate positive relationship ($r = 0.38$, $p < 0.001$). Note that by construction, $\bar{D}_{SG,drug} - \bar{D}_{SG,ctrl} = G_{ht} - 1$. For simplicity, therefore, we show the correlation with $G_{ht}$. This correlation implies that a greater reduction in alpha power from control to drug conditions was associated with an attenuation of the heavy tail weights, and a movement away from the SG transition, towards the P phase. This suggests a link between electrophysiological alpha power and the strength of the local, positive heavy tail connections observed in our models. This is expected, as low-frequency electrophysiological power largely arises from the locally correlated firing of pyramidal neurons.

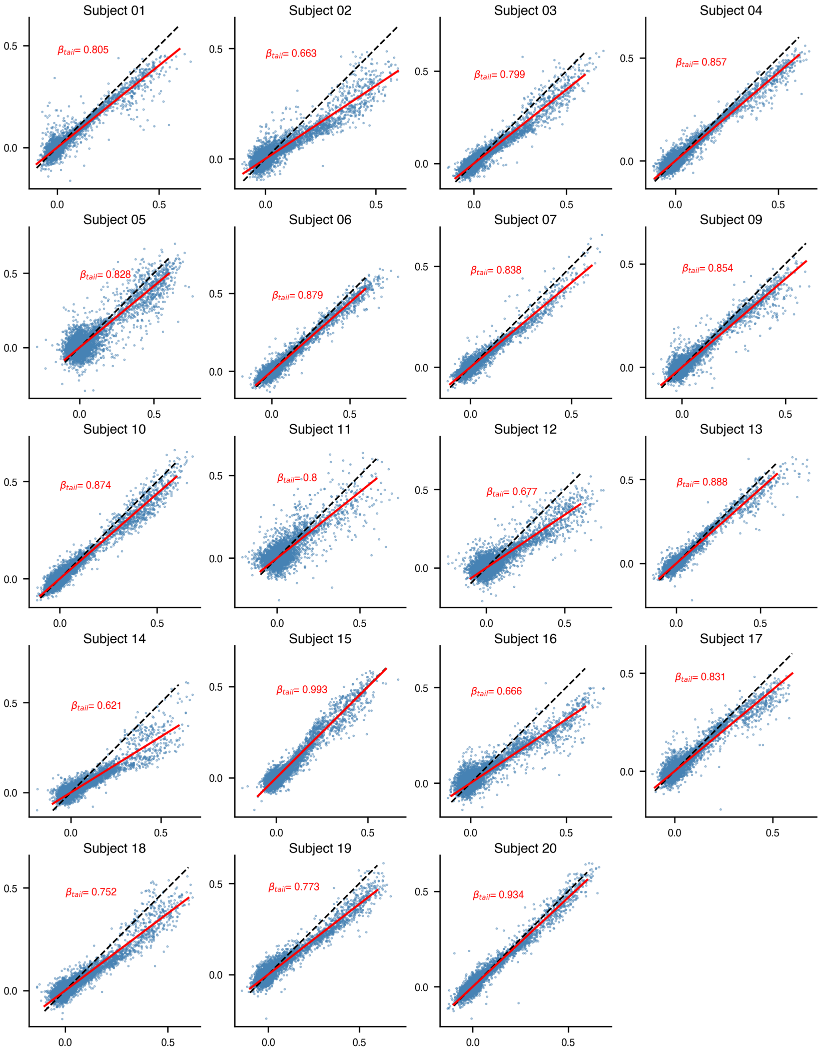


**Supplementary Fig. 6. Within-subject comparison of coupling weights, LSD vs. placebo** The $x$-axis is the weight in the placebo condition and the $y$-axis is the weight in the LSD condition. The black dashed line indicates parity and the red line shows the RTO best fit, whose slope $G_{ht}$ is indicated in red.

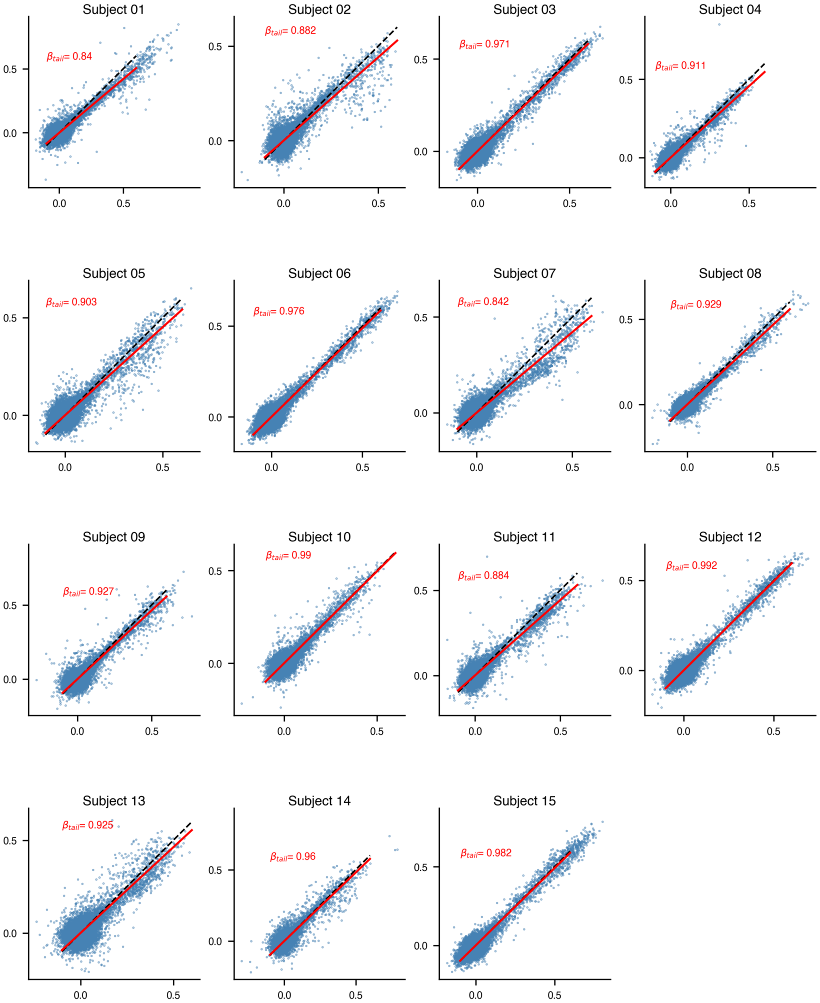



**Supplementary Fig. 7. Within-subject comparison of coupling weights, psilocybin vs. placebo** The $x$-axis is the weight in the placebo condition and the $y$-axis is the weight in the psilocybin condition. The black dashed line indicates parity and the red line shows the RTO best fit, whose slope $G_{ht}$ is indicated in red.

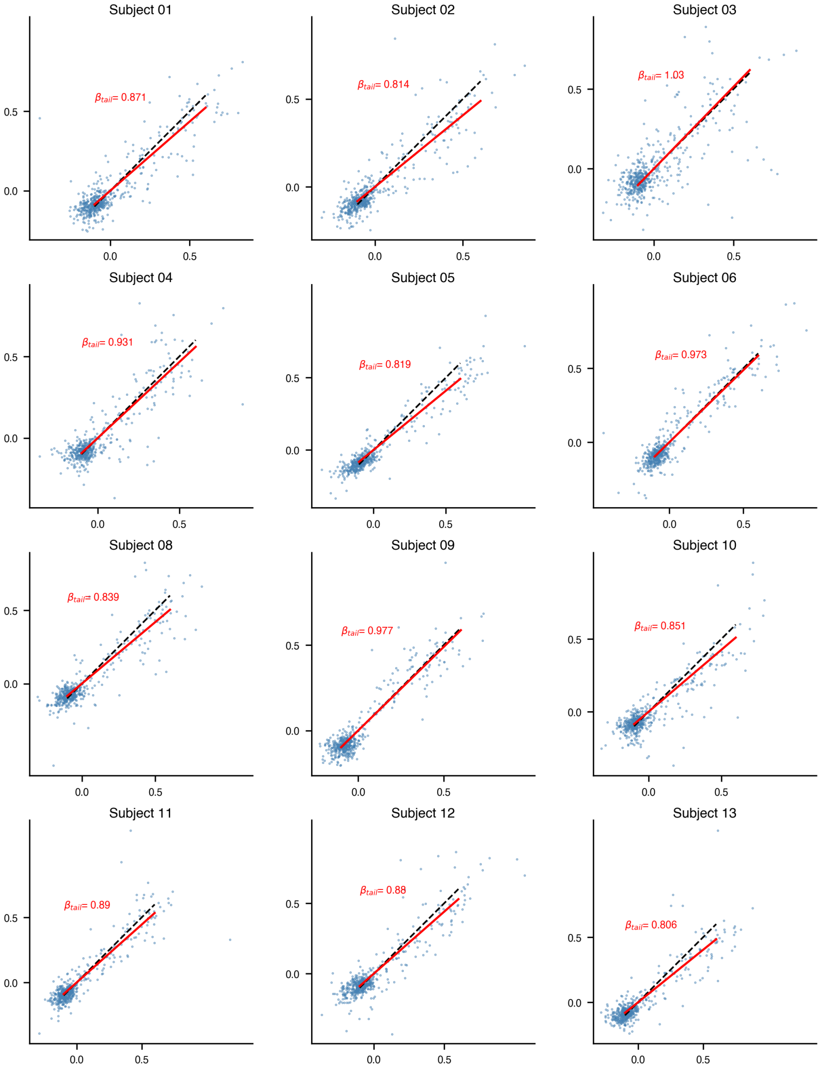


**Supplementary Fig. 8. Within-subject comparison of coupling weights, DMT vs. placebo** The $x$-axis is the weight in the placebo condition and the $y$-axis is the weight in the DMT condition. The black dashed line indicates parity and the red line shows the RTO best fit, whose slope $G_{ht}$ is indicated in red.

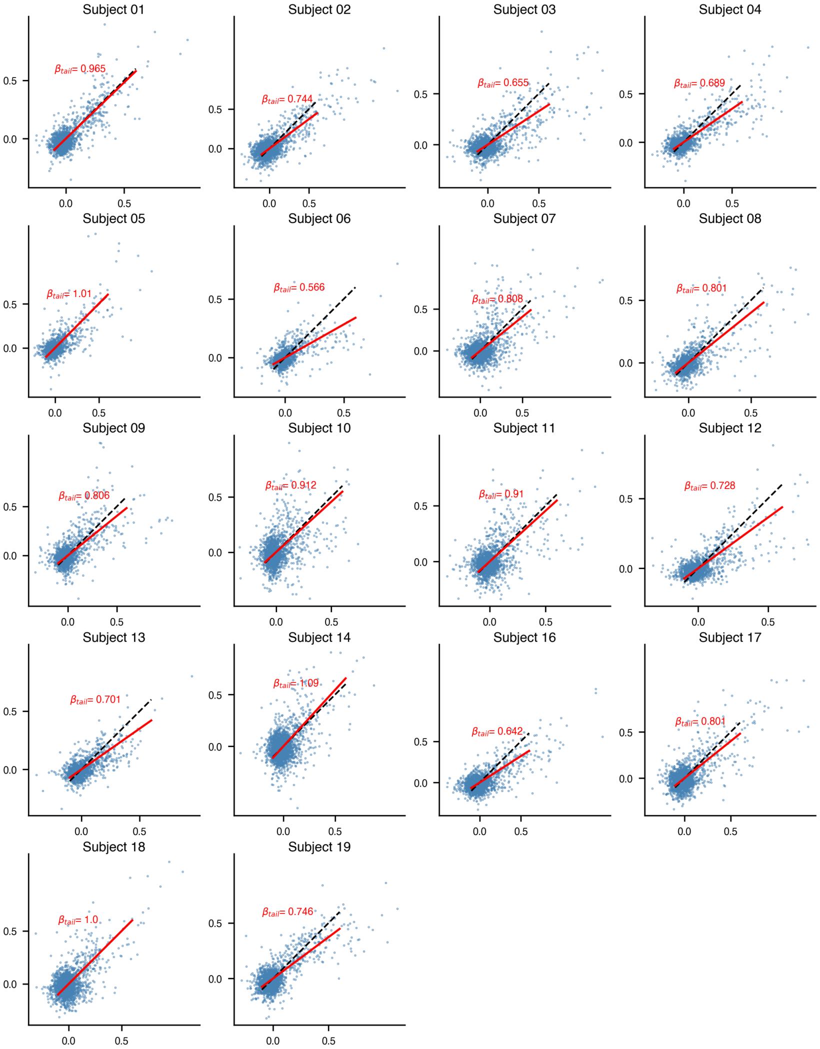


**Supplementary Fig. 9. Within-subject comparison of coupling weights, 5-MeO-DMT vs. rest** The $x$-axis is the weight in the rest condition and the $y$-axis is the weight in the MEO condition. The black dashed line indicates parity and the red line shows the RTO best fit, whose slope $G_{ht}$ is indicated in red.

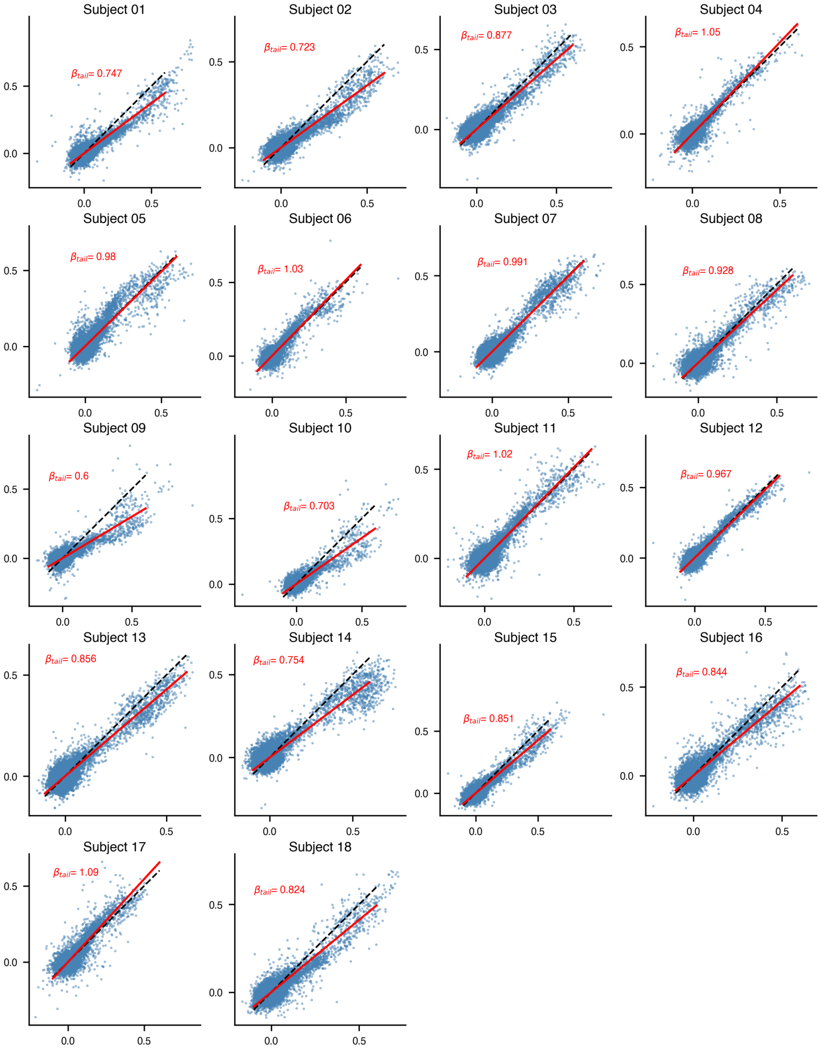


**Supplementary Fig. 10. Within-subject comparison of coupling weights, ketamine vs. placebo** The $x$-axis is the weight in the placebo condition and the $y$-axis is the weight in the ketamine condition. The black dashed line indicates parity and the red line shows the RTO best fit, whose slope $G_{ht}$ is indicated in red.

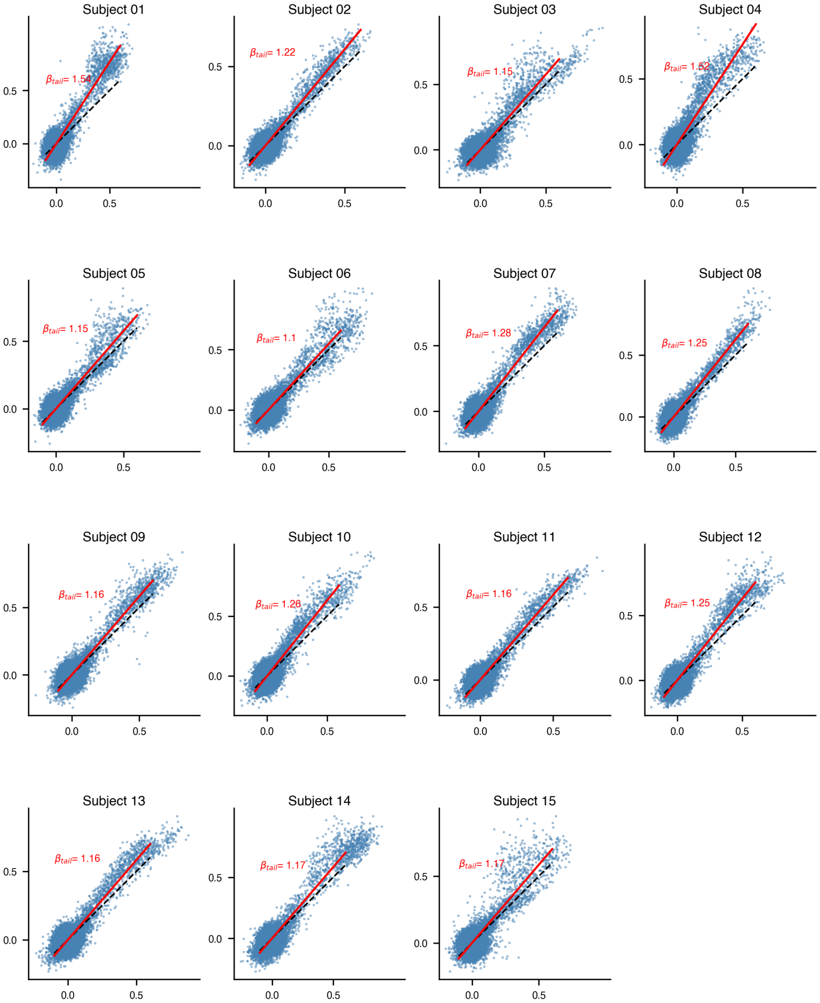


**Supplementary Fig. 11. Within-subject comparison of coupling weights, tiagabine vs. placebo** The $x$-axis is the weight in the placebo condition and the $y$-axis is the weight in the tiagabine condition. The black dashed line indicates parity and the red line shows the RTO best fit, whose slope $G_{ht}$ is indicated in red.

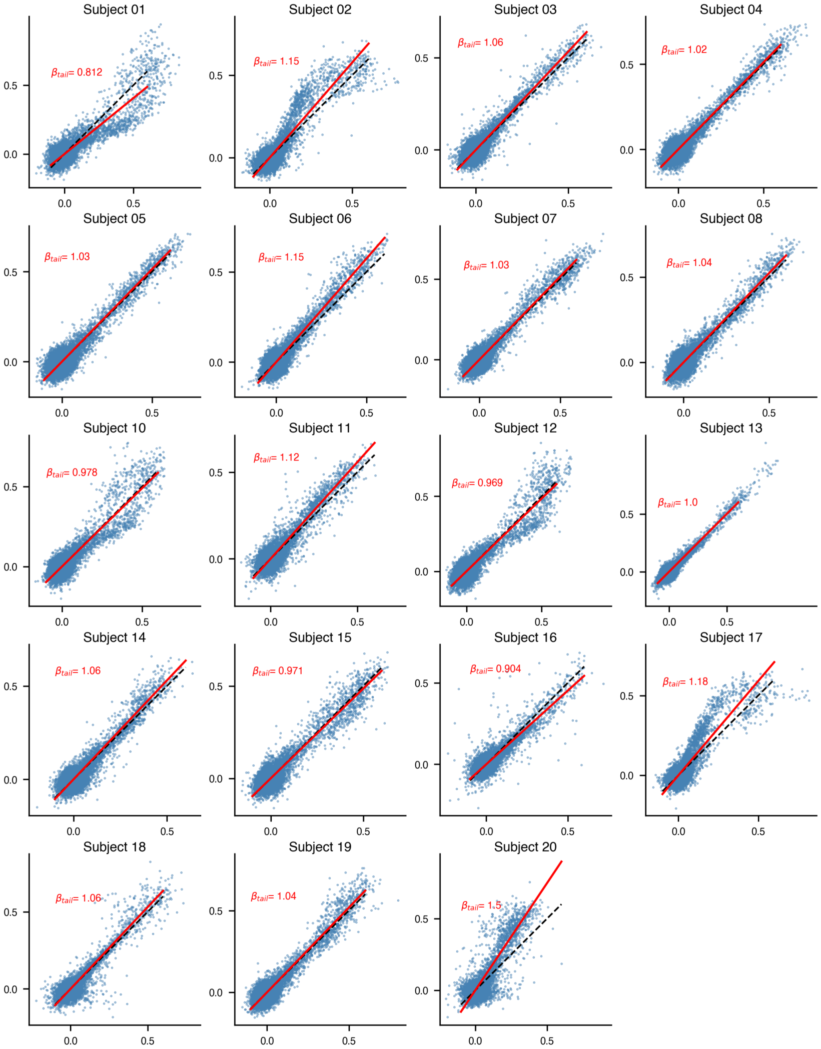


**Supplementary Fig. 12. Within-subject comparison of coupling weights, perampanel vs. placebo** The $x$-axis is the weight in the placebo condition and the $y$-axis is the weight in the perampanel condition. The black dashed line indicates parity and the red line shows the RTO best fit, whose slope $G_{ht}$ is indicated in red.
